# A transient physics-informed neural network surrogate for patient-specific hepatic arterial hemodynamics and yttrium-90 radioembolization dosimetry

**DOI:** 10.64898/2026.12.17.775041

**Authors:** Erfan Taatizadeh, Nisanth Kumar Panneerselvam, Emilie Roncali

**Affiliations:** Department of Biomedical Engineering, University of California, Davis, CA, USA; Department of Radiology, University of California, Davis Health, Sacramento, CA, USA

**Keywords:** physics-informed neural networks, hepatic artery, computational fluid dynamics, yttrium-90 radioembolization, personalized dosimetry, Windkessel boundary conditions, surrogate modeling, liver cancer

## Abstract

Transarterial radioembolization with yttrium-90 (Y-90) microspheres relies on blood flow to carry the microspheres, whose final location is set by the arterial flow field at the time of injection. Patient-specific computational fluid dynamics (CFD) simulations of the hepatic arteries can estimate this flow field, but a transient simulation of a multi-outlet (e.g., 46) hepatic arterial tree is computationally expensive and must be repeated whenever a boundary condition, catheter position or injection timing changes. We evaluated whether a physics-informed neural network (PINN) could reproduce a transient finite-element solution of a patient-specific hepatic arterial tree over a cardiac cycle closely enough to preserve the downstream absorbed-dose distribution.

A multi-scale Fourier-feature PINN was trained on the hepatic arterial tree of one patient, with one inlet and 46 terminal outlets feeding liver segments V–VIII and a tumor territory. The training loss combined the incompressible Navier-Stokes equation residuals, the inlet flow, no-slip walls, the three-element Windkessel condition of the reference at every outlet, weighted by the pressure level of the outlet, a penalty on backflow through the outlets, a balance between total outflow and inflow, an initial condition and a data term drawn from a transient finite-element CFD solution of the same patient geometry with the same outlet conditions; only 0.46% of the reference space-time samples entered the data term. The cycle-mean outlet flows of the PINN and of the CFD solutions were converted into Y-90 absorbed-dose maps with the same dose calculation and compared.

Pooled over all mesh nodes and valid timesteps, the PINN recovered pressure with a coefficient of determination *R*^2^ above 0.999 and velocity with *R*^2^ = 0.96 for the velocity magnitude and 0.97 for the velocity vector, and both values held at the 97.7% of nodes that never supplied a data sample. The network conserved mass over the cycle to within 0.2%, no outlet had a reversed cycle-mean flow, and the outlet flow split followed the reference split closely (Pearson correlation *r* = 0.997), with 0.2% of the injected activity assigned to a different territory. The perfused volume (the volume receiving at least 1 Gy), the mean dose within it and the isodose volumes differed from the reference by 0.2% to 0.3%, and the activities of the tumor territory and of the four liver segments by at most 2.5%. Over four independent training runs, the dose endpoints stayed within 0.6% of the reference and the territory activities within 9.7%.

In summary, our single transient PINN could reproduce the space-time hemodynamics of a patient-specific hepatic arterial tree accurately enough that organ-level Y-90 dose endpoints stayed within 1% of the reference CFD-based values and the activity of every perfusion territory within 10%. The PINN provides a continuously differentiable field that can be queried at any point and time without a mesh. The remaining differences were concentrated at the outlets with the smallest caps, whose flow varied between training runs, indicating that such outlets remain the main target for improving surrogate-based planning.

## 1. Introduction

Transarterial radioembolization is an established locoregional treatment for primary and metastatic liver cancer in patients who are not surgical candidates [1]. The treatment relies on the dual blood supply of the liver: hepatic tumors draw almost all of their blood supply from the hepatic artery, whereas healthy parenchyma is perfused predominantly by the portal vein (about 80%) [2]. Radioactive yttrium-90 (Y-90) microspheres injected into a hepatic arterial branch are therefore carried preferentially into tumor tissue. The amount of injected activity that reaches the tumor depends on the path each microsphere takes through the arterial tree during injection [1], [3], [4].

Because microspheres are carried passively by the blood, the absorbed-dose distribution is determined by the arterial flow field. This observation motivated a decade of work applying patient-specific computational fluid dynamics (CFD) to hepatic arterial anatomy [3], [4], [5], [6], [7], [8], with the aim of predicting, before treatment, how the microspheres injected from a given catheter position distribute among the liver segments and the tumor. In the CFD-based dosimetry of Roncali et al. [5], every outlet received a number of microspheres proportional to its share of the flow, the spheres were deposited just downstream of that outlet, and the activity distribution was convolved with a Monte Carlo dose-point kernel for Y-90. The resulting absorbed-dose map was qualitatively consistent with post-treatment Y-90 positron emission tomography/computed tomography (PET/CT) [5]. In an *in vivo* validation of another CFD model in three patients, predicted segmental activities agreed with Y-90 PET/CT to within a few percentage points on average [9]. Related studies have shown how strongly the predicted flow and microsphere distribution depend on the outlet boundary conditions [6], [7], and on catheter type, tip position and injection velocity [8], [10], [11]. These works led to several inlet models that represent the catheter [12]. Although these models show promise for radioembolization planning, their practical obstacle is their computational cost. Transient particle-hemodynamic simulations of a hepatic arterial tree remain computationally expensive even after careful simplification [13], and every change to the injection site, catheter, assumed cardiac output or outlet impedance model requires a new solution. This cost rules out re-planning during the procedure, when the catheter tip may not be where it was during the planning session, a difference that dominates the mismatch between pretreatment and treatment distributions [8].

Physics-informed neural networks (PINNs) approach the problem differently [14], [15], [16]. Instead of discretizing the domain, a PINN represents the solution as a continuous function of space and time and trains a network to minimize the residual of the governing equations at collocation points, together with residuals for the boundary and initial conditions. The PINN is thus mesh-free, continuously differentiable and evaluable at any point without interpolation. Adding a data term, which penalizes the difference between the network output and sparse measurements or simulation samples, turns the PINN into a hybrid model constrained by both physics and data, with increased accuracy [17]. In the field of biomedical flow modeling, the approach has matured quickly [18]. Applications include pressure estimation from four-dimensional flow magnetic resonance imaging (MRI) [19], cerebral hemodynamics [20], near-wall flow recovery [21], aortic hemodynamics [22], four-dimensional flow prediction [23], aortic dissection [24], Windkessel parameter inference [25] and aneurysm flow surrogates [26]; for three-dimensional blood flow, accuracy also depends on the network architecture [27]. Beyond blood flow, PINNs have been applied to unsteady three-dimensional Navier-Stokes problems, from Beltrami flow to turbulent channel flow [28], and to unsteady two-dimensional flow past multiple obstacles [29].

Transient three-dimensional PINNs remain difficult to train, with well-documented failure modes. For example, stiff or multi-scale problems induce optimization pathologies, in which the network converges to a trivial or spurious solution that satisfies the residual without resembling the true field [30], [31], [32]. Fully connected networks are prone to spectral bias, meaning they fit the smooth, low-frequency part of a target before its sharp features [33]. This bias is a problem in a vascular tree, where a narrow, fast jet is typically surrounded by slow flow. Fourier-feature input encodings, sine activations and multiplicative filter networks can reduce this bias [34], [35], [36]. Multi-scale Fourier architectures, in which several frequency bands share one network body, are effective when spatial and temporal scales differ by orders of magnitude [37]. A further difficulty is that the loss function is the sum of several competing terms — the residual of the partial differential equation (PDE) and one term for each boundary condition. Methods that balance them during training have been proposed [38], [39].

Hepatic arterial flow combines multiple challenges: the geometry is a highly asymmetric tree in which the inlet diameter exceeds that of the smallest terminal branch by roughly a factor of 10; the cardiac period spans 45 convective time units, so slow waveform modulation and fast convective transport must be represented together; and the outlets cannot be left at zero pressure but must present a physiological impedance, since the downstream microvasculature largely determines how flow divides [6], [7]. Prior PINN work on hemodynamics has largely addressed single vessels, bifurcations or aneurysms with a handful of outlets [22], [26], [27]. To our knowledge, no transient PINN has been reported for a hepatic arterial tree with several dozen impedance-terminated outlets, and no transient PINN has been evaluated on the clinically relevant endpoint, the absorbed-dose distribution. Data-driven surrogates of radioembolization CFD have predicted the Y-90 distribution from CFD results [40] and replaced patient-specific CFD with Gaussian-process regression for sensitivity analysis [41], and digital twins built on CFD and physics-informed networks have been proposed for treatment planning [42], but none of these resolves the transient flow field itself.

In radioembolization the quantity of interest is how the injected activity is divided among perfused territories. A surrogate with high pointwise accuracy could still misallocate flow among small distal branches, and one with modest pointwise error could still preserve the flow split if its errors average out across outlets; only an end-to-end evaluation distinguishes these cases.

In this paper, we extend a steady PINN previously developed for the same geometry with zero-pressure outlets and evaluated on the dose distribution [43] to the full cardiac cycle with impedance-terminated outlets (Figure 1). We train a multi-scale Fourier-feature PINN on a patient-specific hepatic arterial geometry with 46 outlets, each terminated by the three-element Windkessel condition of the reference finite-element model (Figure 2). The network is supervised by a sparse subset of a transient finite-element solution over one cardiac cycle while it minimizes the incompressible Navier-Stokes residual. It therefore matches the reference where data are available, and the governing equations constrain it throughout the domain. We then convert the cycle-mean outlet flows of the network and of the finite-element solution into absorbed-dose maps with an established Y-90 dose calculation and compare the resulting dose maps, dose-volume histograms and per-territory activities. Three questions lead the study: (1) how accurately does the surrogate reproduce the transient field; (2) where are its errors largest; and (3) do these errors alter the dose distribution?

**Figure 1.**
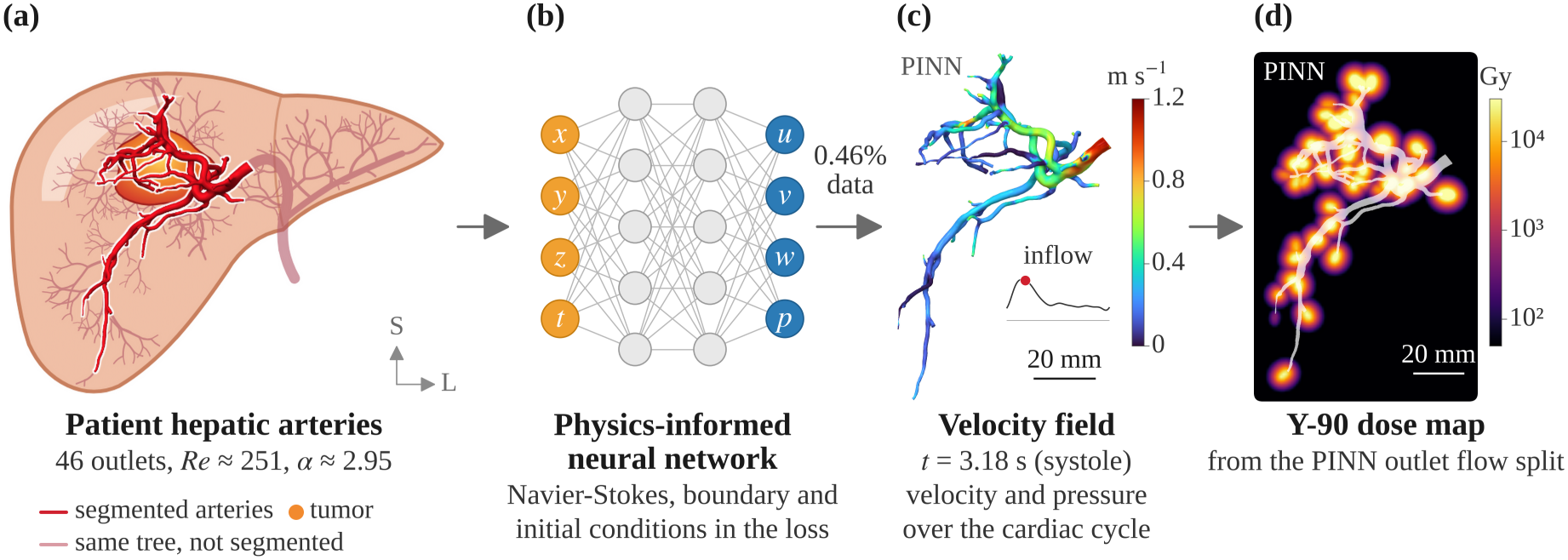
Overview. (a) Patient-specific hepatic arterial tree (schematic) with one inlet and 46 outlets. (b) The PINN maps position and time (*x, y, z, t*) to velocity and pressure (*u, v, w, p*); its loss combines the governing equations, boundary and initial conditions and 0.46% of the finite-element reference samples. (c) PINN velocity magnitude at systole (t = 3.18 s), cross-section maximum; inset, inflow. (d) Dose from the PINN flow split.

**Figure 2.**
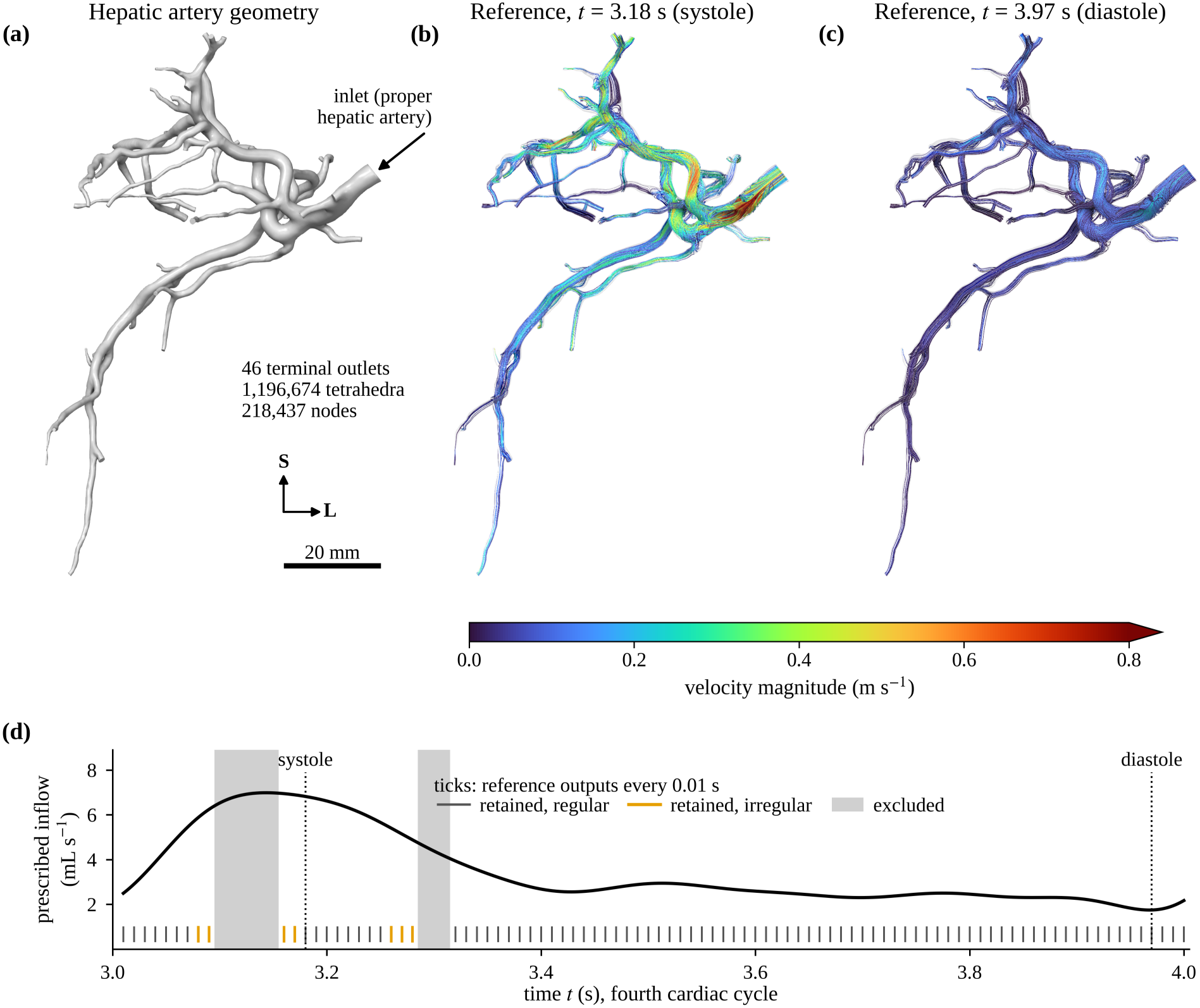
Patient-specific hepatic arterial geometry and transient reference solution, in coronal view (S, superior; L, the patient’s left). (a) Computational domain: inlet (arrow) and 46 terminal outlets; the scale bar applies to (a) to (c). (b) and (c) Reference streamlines colored by velocity magnitude at t = 3.18 s (systole) and 3.97 s (diastole). (d) Prescribed inflow over the analyzed cycle, with the excluded (gray) and the retained but irregular (orange) timesteps of the reference solution (Section 2.5); dotted lines, the instants of (b) and (c).

## 2. Materials and Methods

We computed a transient finite-element solution for the patient geometry (Sections 2.1 and 2.5), trained a PINN on the governing equations, the boundary and initial conditions and a small sample of that solution (Sections 2.2 to 2.6), and converted the cycle-mean outlet flows of both solutions into absorbed-dose maps with one dosimetry calculation (Section 2.8). Figure 3 summarizes the three stages.

**Figure 3.**
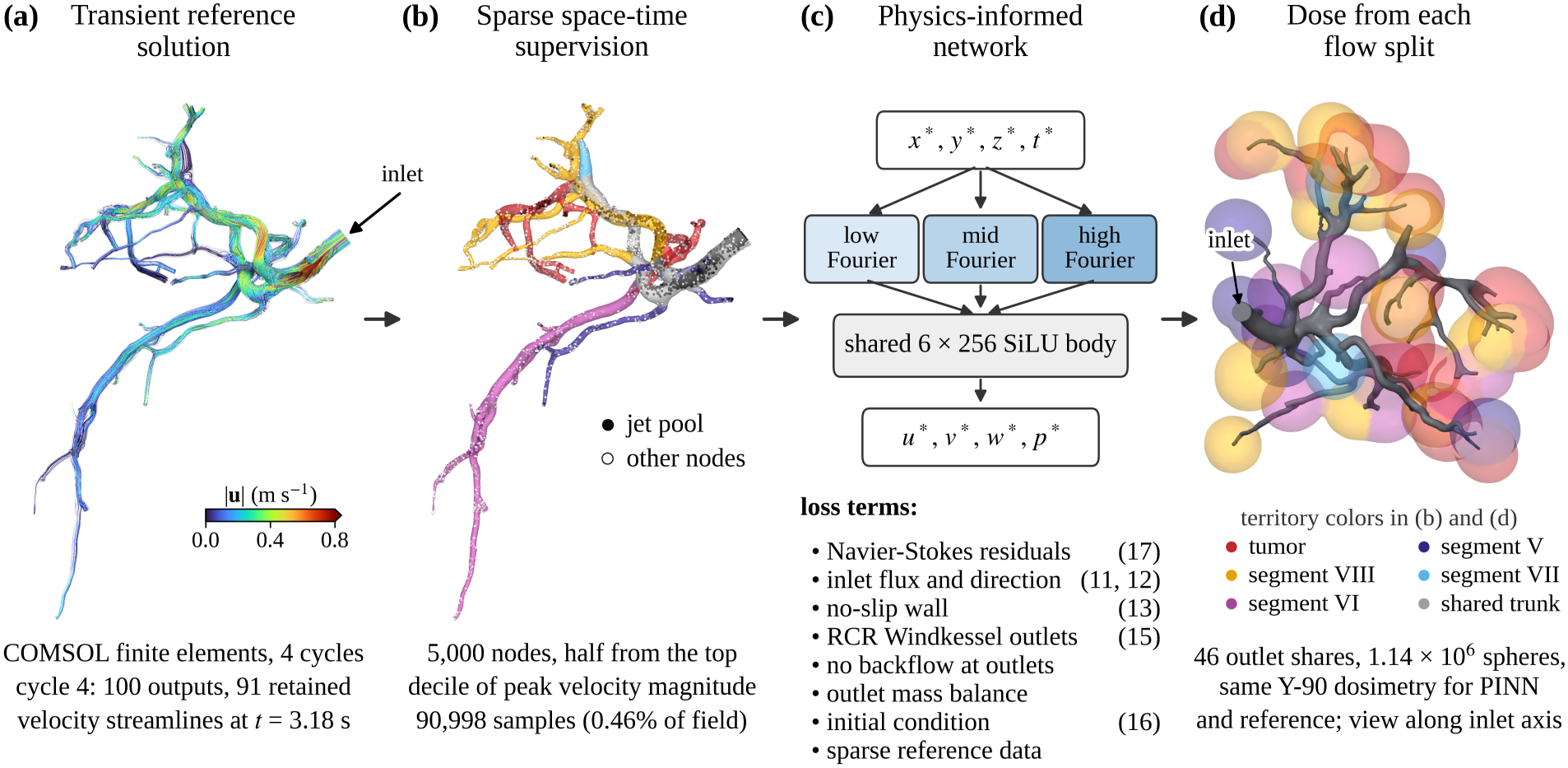
Study design: (a) transient reference solution, (b) sparse space-time supervision with color-coded territories, (c) physics-informed network with its loss terms (equation numbers in parentheses) and (d) dose from each flow split; (a) and (b) are oriented as in Figure 2. In (b), the wall is colored by the territory of the outlets downstream (gray, shared trunk); in (d), the 50 Gy isodose surface of the reference dose is colored by the territory of the nearest outlet, viewed along the inlet axis.

### 2.1 Patient-specific geometry

The geometry is the hepatic arterial tree of a patient treated with Y-90 glass microspheres, first reported in [5] and used for the steady PINN of [43]. Segmentation of a contrast-enhanced cone-beam computed tomography (CBCT) scan produced a watertight triangulated surface of the proper hepatic artery and its branches, with one inlet cap and 46 planar outlet caps (Figure 2(a)). Table 1 summarizes the geometric and hemodynamic parameters.

**Table 1.**
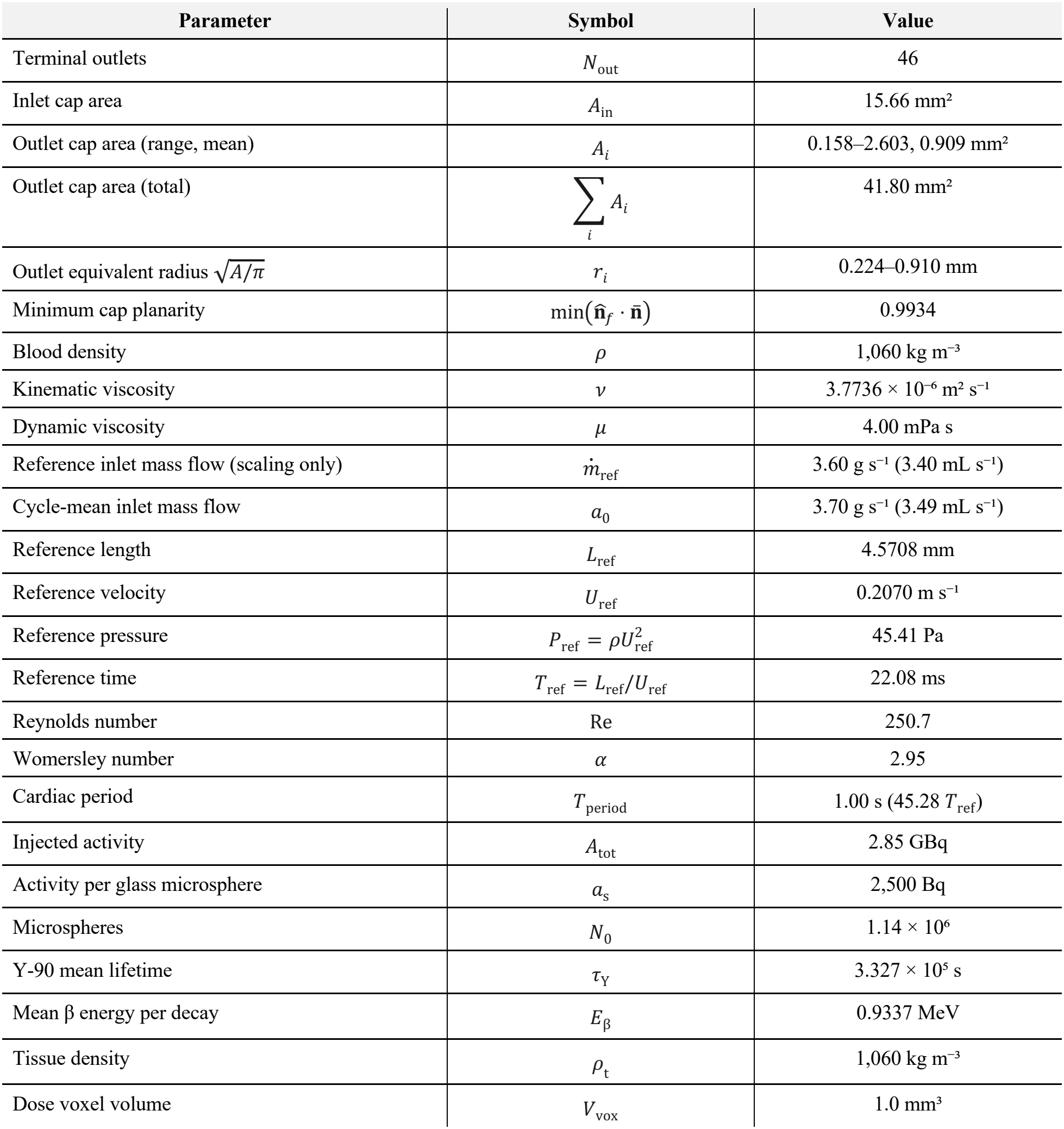
Geometry, blood properties, reference scales and dosimetry inputs of the model.

We took the perfusion territory of each outlet from the original CFDose study of this patient [5] and its impedance from the corresponding outlet boundary of the reference finite-element model (Section 2.4 and Supplementary Section S3). Figure 4 maps the outlets, labeled O01 to O46. The territory labels are used only for reporting and for the dosimetry; they play no role in the flow solution.

**Figure 4.**
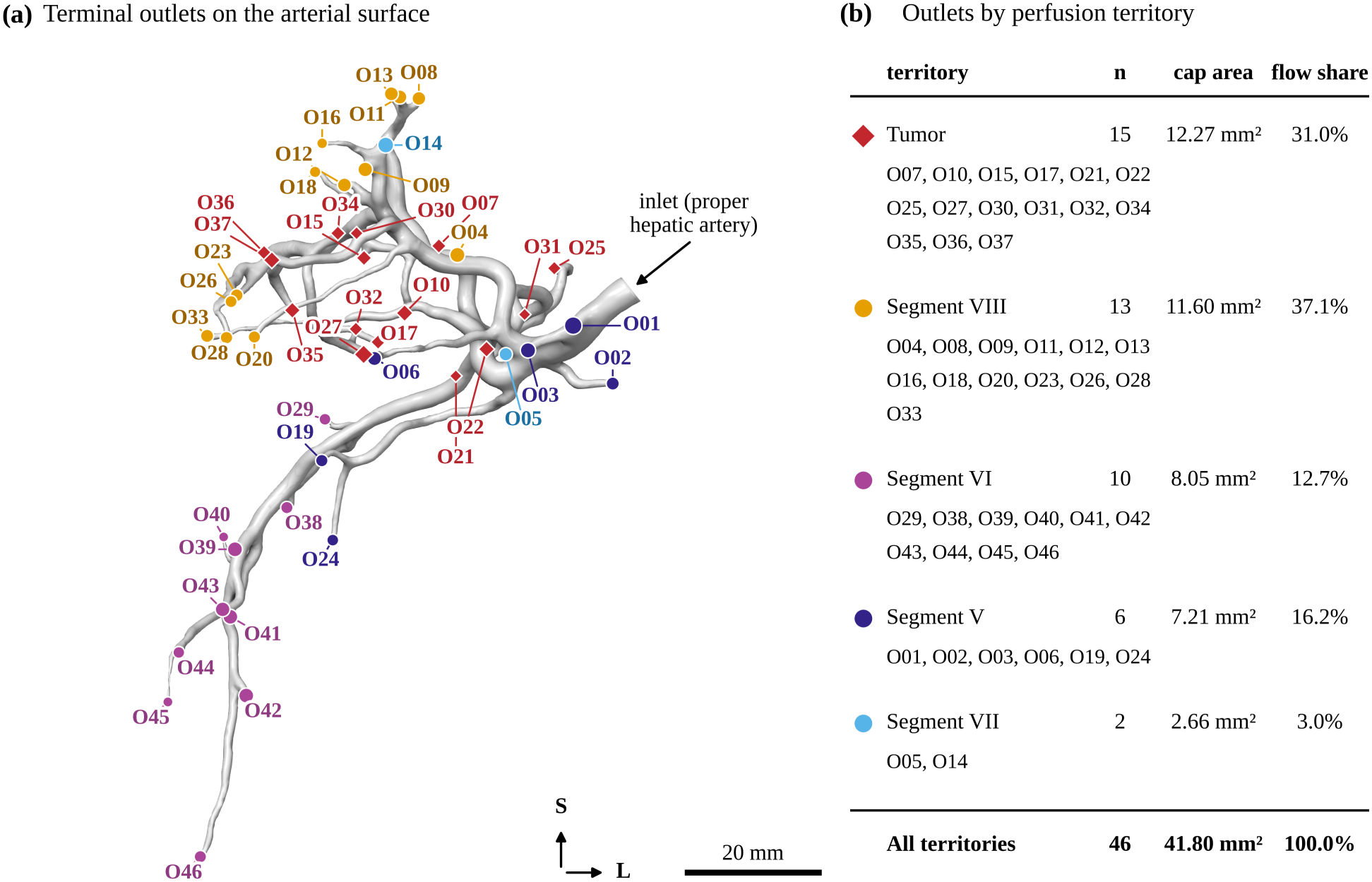
The 46 terminal outlets, oriented as in Figure 2. (a) Outlets O01 to O46 at their cap centroids, colored by perfusion territory (diamonds, tumor outlets; circles, segment outlets); marker size increases with cap area, and the arrow marks the inlet. (b) Number of outlets, total cap area and share of the reference cycle-mean flow for each territory. The outlet numbering follows [43] and the territories follow [5].

### 2.2 Governing equations and nondimensionalization

As in the reference model and our previous work [5], blood was modeled as an incompressible Newtonian fluid with the properties listed in Table 1. In the flow domain *Ω* ⊂ ℝ^3^, whose boundary is partitioned into the inlet cap, the 46 outlet caps and the vessel wall, ∂*Ω* = *Γ*_in_ ∪ *Γ*_out_ ∪ *Γ*_wall_ and *Γ*_out_ =∪_*i*_ *Γ*_*i*_, the unsteady Navier-Stokes equations read:

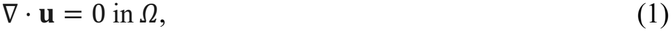

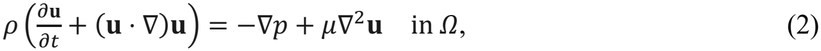

with velocity **u** = (*u, v, w*), static pressure *p*, time *t*, blood density *ρ* and dynamic viscosity *µ* = *ρν*, where *ν* is the kinematic viscosity (Table 1). Retaining the local acceleration ∂**u**/ ∂*t*, the main difference from the steady formulation used previously for this geometry [43], turns the system into an initial-boundary-value problem and introduces a second dimensionless group besides the Reynolds number. Coordinates, time and fields are nondimensionalized with the circumscribed inlet diameter *L*_ref_, a reference bulk velocity *U*_ref_, the convective time *T*_ref_ and the pressure scale 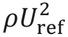 ,

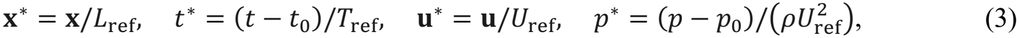

where **x** is the position vector, *t*_0_ = 3.01 s is the start of the analyzed cycle and *p*_0_ = 0 is the gauge zero of the reference solution (scales in Table 1 and Supplementary Eqs. (S1) and (S2)). This leaves a single steady similarity parameter, the Reynolds number,

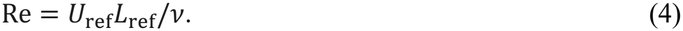

The network is trained on the resulting dimensionless system, in which scaled variables carry an asterisk and gradients are taken with respect to the dimensionless position:

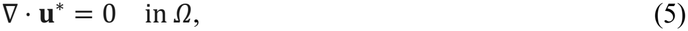

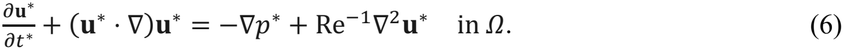

With the values of Table 1, Re = 250.7. The second dimensionless group is the Womersley number, the square root of the ratio of transient inertial to viscous forces over one cardiac period,

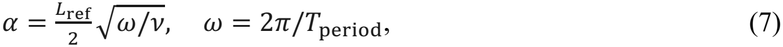

where *ω* is the angular frequency of the cardiac cycle and *T*_period_ is the cardiac period. For a period of 1.00 s, α = 2.95.

### 2.3 Network architecture

We represented the solution with a multi-scale Fourier-feature network [37] implemented in NVIDIA PhysicsNeMo [44]. Figure 5 shows the network together with its loss terms.

**Figure 5.**
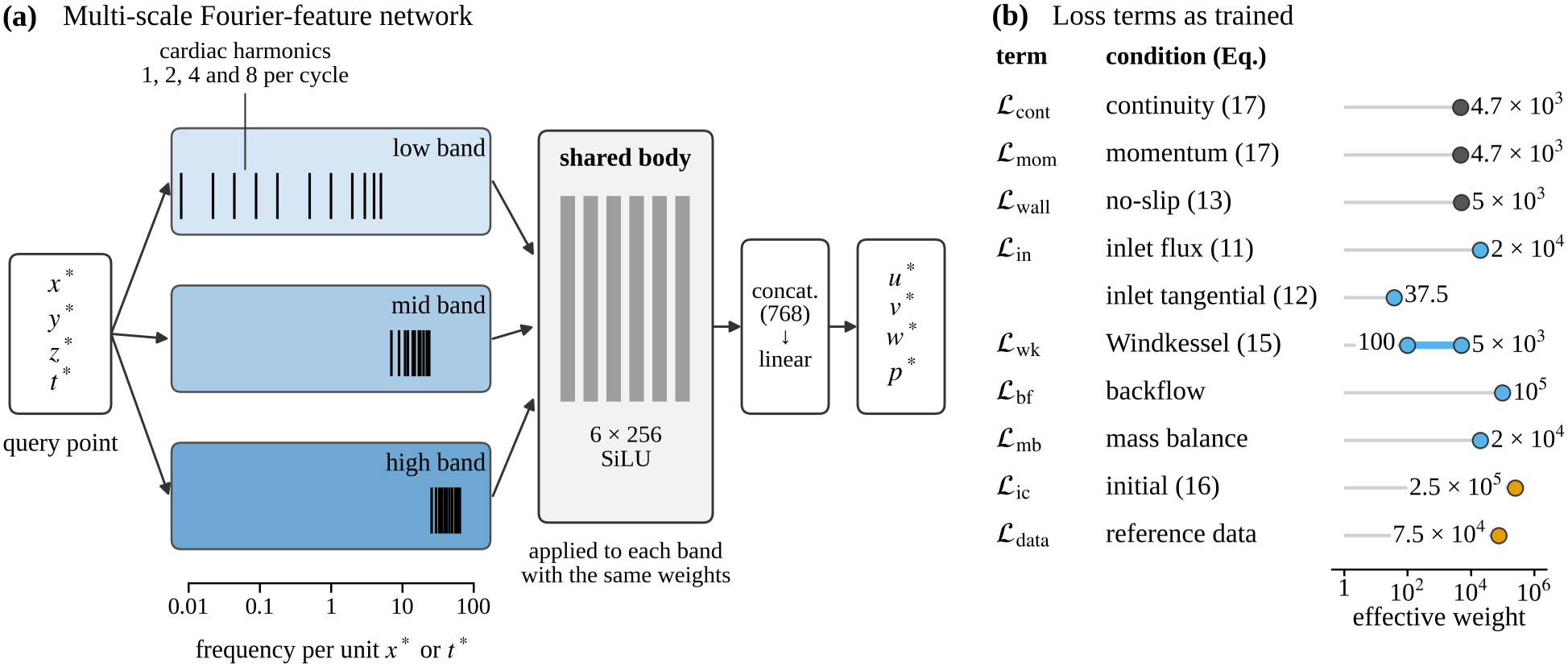
Network and loss terms. (a) Dimensionless position and time (*x*^∗^, *y*^∗^, *z*^∗^, *t*^∗^) are encoded with low-, mid- and high-frequency Fourier features (vertical lines mark the frequencies of each band). A single shared fully connected body processes every band, and a linear layer maps the concatenated outputs to *u*^∗^, *v*^∗^, *w*^∗^ and *p*^∗^. (b) The nine loss terms of Eq. (18) and their effective weights (Section 2.6): gray and orange, batch sums with weights 1 and 50; blue, inlet and outlet terms (bars show the range over the outlets).

Formally, the network maps the space-time coordinates to the four field variables through the trainable parameters θ,

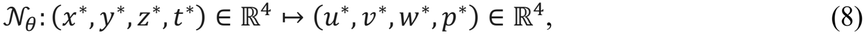

where *N*_*θ*_ denotes the network, *x*^∗^, *y*^∗^, *z*^∗^ and *t*^∗^ are the dimensionless coordinates and time of Eq. (3), and *u*^∗^, *v*^∗^, *w*^∗^ and *p*^∗^ are the dimensionless velocity components and pressure. Writing **ξ** for the four-dimensional input and *ξ*_*a*_ for its *a*-th component, each of the three frequency bands *m* applies its own axis-aligned Fourier-feature embedding with frequency set *F*_*m*_,

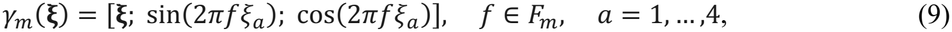

where *γ*_*m*_ is the embedding of band *m, f* is a frequency, *a* indexes the four inputs, and the sine and cosine blocks run over every pairing of a frequency in *F*_*m*_ with an input axis. The low band contains the first, second, fourth and eighth cardiac harmonics, the mid band targets vessel branching and the high band sharp wall transitions (Supplementary Section S2). Each band has eleven frequencies, and a single fully connected body of six layers with 256 sigmoid linear units (SiLU) each processes every band with the same weights, before a final linear layer maps the concatenated band outputs to (*u*^∗^, *v*^∗^, *w*^∗^, *p*^∗^). We enabled weight normalization [45] but used neither skip connections [46] nor adaptive activations.

We chose this multi-scale architecture because the flow in a hepatic arterial tree spans very different scales. Narrow, fast jets coexist with slow flow in the distal branches, the inlet diameter exceeds that of the smallest terminal branch by roughly a factor of 10, and the cardiac period spans 45 convective time units. A fully connected network tends to fit the smooth, low-frequency part of such a field before its sharp features, and band-separated Fourier embeddings mitigate this spectral bias [34], [37].

### 2.4 Boundary and initial conditions

#### Inlet

The inlet mass flow rate was prescribed as a Fourier series in physical time with a period of 1.00 s (60 beats per minute), fitted to a Doppler-derived waveform and checked against the inlet flux of the reference solution. As in the reference model, whose inlet is a mass-flow boundary, the condition fixes the flux through the cap and the direction of the velocity on it (Eqs. (11) and (12)) but leaves the velocity profile free.

The prescribed mass flow is as follows:

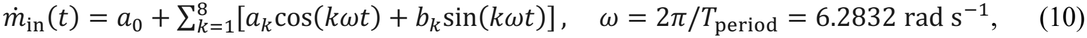

where *t* is the physical time, *a*_0_ is the cycle-mean mass flow, *a*_*k*_ and *b*_*k*_ are the coefficients of harmonic *k* (Supplementary Section S3) and *ω* is the angular frequency of the cardiac cycle. In nondimensional form, the prescribed inflow 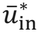 is the mean axial velocity over the circumscribed inlet disc in units of *U*_ref_ (Supplementary Eq. (S8)).

Before training, the geometry is translated and rotated so that the inlet centroid lies at the origin and the inward inlet normal points along +z. At every instant, the flux of the network through the inlet cap is constrained to the prescribed flux,

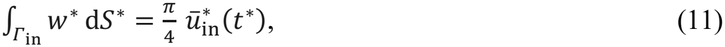

where *w*^∗^ is the velocity component along the inlet normal, d*S*^∗^ is the dimensionless area element on the cap and the factor π/4 converts the disc-mean velocity of the prescribed inflow into a flux; the integral is evaluated by Monte Carlo quadrature (Supplementary Section S3). The two tangential components are held at zero pointwise,

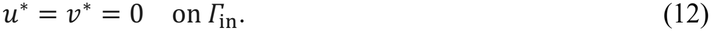

#### Walls

A no-slip condition with unit loss weight was imposed on the vessel wall:

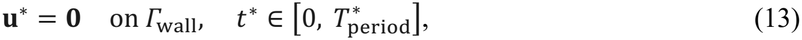

where 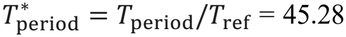. No wall-pressure condition was imposed; the pressure level in the domain is set by the outlet conditions below and by the assimilated pressure data.

#### Outlets

In the reference model (Section 2.5), each of the 46 outlets is terminated by a three-element (RCR) Windkessel condition, which represents the lumped impedance of the microvascular bed fed by that outlet: a proximal resistance in series with a compliance that drains through a distal resistance to zero pressure. With equal proximal and distal resistances *R*_*i*_, as in the reference model, the outlet pressure obeys

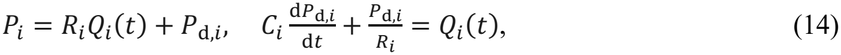

where *Q*_*i*_(*t*) is the flux leaving the cap *Γ*_*i*_, *P*_*i*_ (*t*) is the pressure on the cap, *P*_*d, i*_ is the pressure of the distal compartment and *C*_*i*_ is its compliance. The network is queried at isolated space-time points rather than marched in time. We therefore eliminate the distal pressure, which leaves a single relation between the cap pressure, the cap flux and their time derivatives that the network can evaluate by automatic differentiation.

In dimensionless form, it is imposed on each cap as

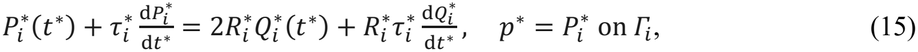

where 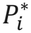 and 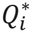 are the dimensionless pressure and flux of the cap, and 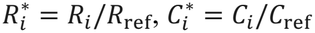 and 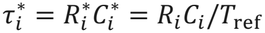 are the dimensionless resistance, compliance and time constant of the outlet (Supplementary Eq. (S9)); the resistances and compliances are those of the reference finite-element model (Supplementary Section S3 and Table S1). The second relationship holds the pressure uniform over the cap, as the outlet boundary of the reference model does. Equation (15) is equivalent to Eq. (14), and because the time constants are short (at most 3.1% of the cardiac period), it acts at most outlets as a resistive load of twice the outlet resistance.

The condition enters the loss at all 46 outlets, although the reference solution itself departs from it, by at most 28 Pa, at the seven outlets with the smallest caps (O16, O18, O21, O30, O31, O40 and O45; together 6.7% of the reference flow; Supplementary Section S3).

The outlet boundaries of the reference model also suppress backflow, and only 0.03% of the outflow of the reference solution enters through the caps. The network receives the same condition as a penalty on the inward normal velocity at the cap samples, and where its velocity is inward, the residual of Eq. (15) counts only if the pressure exceeds its target.

The flux and the pressure in Eq. (15) are evaluated on stratified samples of each cap, drawn at new times at every step (Supplementary Section S3). Gradients propagate through the predicted pressure, through the velocity field that determines 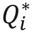 and through their time derivatives, and training therefore adjusts the outlet pressure and the outlet flux together. The same flux estimates enter a mass-balance condition, 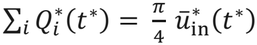, which ties the total outflow to the prescribed inflow at every sampled instant.

Because the residual of Eq. (15) is a pressure, its size follows the pressure level of the outlet, which ranges from 0.4 to 554 Pa in the reference solution (root mean square 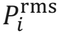 over the cycle), and the low-pressure outlets would hardly count in a plain mean of the squared residuals. We therefore multiply the squared residual of outlet *i* by a weight 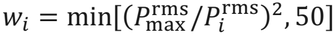, where 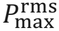 is the largest of the 46 values (Supplementary Section S3).

The seven outlets with the smallest caps keep a weight of 1, because the reference itself departs from Eq. (14) there, and at the three other outlets below 16 Pa (O20, O28 and O33), the pressure enters the residual as a fixed value, which stops the network from satisfying Eq. (15) by lowering pressure and flux together. These weights depend little on the reference: computed from the cap pressures of a network trained with equal weights instead of from those of the reference, they change by less than 10% at 35 to 37 of the 39 weighted outlets, depending on the training run (Supplementary Section S3).

#### Initial condition

The field at *t*^∗^ = 0 was constrained to the first retained timestep of the reference solution, interpolated by nearest neighbor onto a set *Ω*_ic_ of 10,000 interior points:

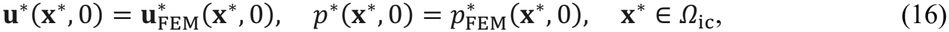

where the subscript FEM denotes the reference solution computed with the finite-element method (FEM) in COMSOL Multiphysics (Section 2.5). Because Eq. (6) is first order in time, this condition closes the problem; without it, viscous transients, which decay over 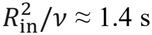, longer than the cycle, would also satisfy the residual and the boundary conditions.

### 2.5 Reference solution and data assimilation

The reference solution is a transient finite-element simulation in COMSOL Multiphysics® version 6.1 (COMSOL AB, Stockholm, Sweden) [47] with the same geometry, fluid properties, inlet waveform and outlet impedances, on an unstructured mesh of 1,196,674 tetrahedra (218,437 nodes) adopted after a mesh-independence test, with a relative solver tolerance of 0.005 and an output interval of 0.01 s. The mesh boundary lies a median of 27 µm inside the triangulated surface used by the network and encloses 8.7% less volume. Four cardiac cycles were computed (23 h; Supplementary Section S4), and the fourth (t = 3.01–4.00 s), periodic as confirmed by a cycle-to-cycle convergence test, was extracted at 100 timesteps as the reference.

Nine timesteps in two windows (t = 3.10–3.15 s and 3.29–3.31 s), which cover 9% of the cycle and 15.5% of the inflow volume and include the inflow peak at t = 3.14 s, did not converge and were excluded, leaving 91 retained timesteps (Supplementary Section S5). Seven retained timesteps next to these windows (*t* = 3.08, 3.09, 3.16, 3.17 and 3.26–3.28 s) are also irregular, with velocity magnitudes above 6 *U*_ref_; they were kept, and Section 3 also reports the metrics on the other 84 timesteps, which we call regular. A pointwise outlier filter removed samples with |*p*^∗^| > 30 or |*U*^∗^| > 12 (218 of 19.88 million space-time points).

A data-assimilation term supervised the network on a sparse subset of the reference field. Because jet regions (narrow streams of fast flow, with |*U*^∗^| > 3) occupy only 0.16% of the space-time points, we used jet-aware sampling: 5,000 fixed mesh nodes (2.3% of the mesh), half from the top decile of peak velocity magnitude and half uniformly from the rest (Figure 3(b)). A random 20% of their samples at the 91 retained timesteps (0.46% of the reference space-time field) enter the data loss, and the rest form the validation set. This number of nodes matches the practical minimum found for the steady problem on this geometry [43].

### 2.6 Training

Inside the flow domain, the governing equations are imposed through their residuals, which are computed from derivatives of the network outputs obtained by automatic differentiation,

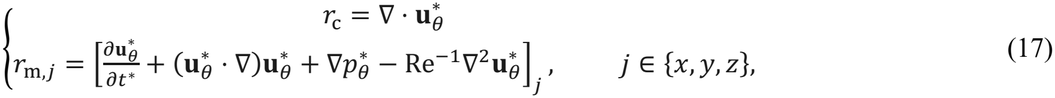

where *r*_c_ is the continuity residual, *r*_m,*j*_ is the momentum residual in direction *j*, and 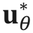 and 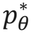 are the velocity and the pressure predicted by the network. Both residuals are zero for an exact solution of Eqs. (5) and (6). The network is trained by minimizing a composite objective assembled from these residuals and from each of the constraints of Sections 2.4 and 2.5,

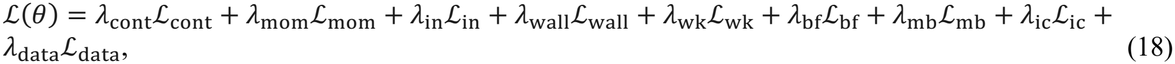

where ℒ(*θ*) is the total loss, each *λ* is the weight of its term and the nine terms are, in order, the continuity and momentum residuals of Eq. (17), the inlet, no-slip, Windkessel, backflow, mass-balance and initial conditions of Section 2.4, and the data term of Section 2.5. Each term sums its squared residuals over the points drawn for it at each step (Supplementary Table S2), except the inlet-flux, Windkessel, backflow and mass-balance terms, which are means, and the Windkessel residual is multiplied by the weight of its outlet (Section 2.4).

The weights are fixed at *λ*_ic_ = *λ*_data_ = 50, *λ*_cont_ = *λ*_mom_ = *λ*_wall_ = 1, *λ*_wk_ = 100, *λ*_bf_ = 10^5^ and *λ*_mb_ = 2 × 10^4^ (inlet term: 2 × 10^4^ for the flux and 50 for the tangential part). The inlet-flux, Windkessel and mass-balance weights bring the gradients of these terms to the order of that of the data term, and the backflow weight brings the inflow through the outlet caps down to the level of the reference (Section 3.4 and Supplementary Section S10); Figure 5(b) gives the effective weights. The weighted terms are simply added, without gradient-norm [38] or neural-tangent-kernel [48] re-weighting.

The Adam optimizer [49] minimizes ℒ(*θ*) for 200,000 steps with a learning rate that starts at 10^−3^ and decays exponentially by a factor of 0.95 every 20,000 steps, with gradient-norm clipping at 0.5 (Supplementary Section S4 and Table S2). Training took 10.3 h on a single 16 GB NVIDIA RTX 5070 Ti graphics processing unit.

To measure the variability between training runs, we repeated the training three times with different global random seeds, which change every random draw (Supplementary Section S9). Throughout the paper, we evaluate the network at the final step of the first run; Section 3.6 reports the repeats.

### 2.7 Evaluation metrics

We computed all accuracy metrics at the 218,437 mesh nodes and the 91 retained timesteps. For the velocity magnitude |*U*^∗^|, the velocity vector **u**^∗^ and the pressure *p*^∗^, we report the coefficient of determination *R*^2^, the relative *L*_2_ error, the root-mean-square error (RMSE), the mean absolute error (MAE) and the bias (Supplementary Section S5). The three components of the velocity vector are taken together, which makes its metrics independent of the orientation of the axes, and its direction is compared through the angle between the predicted and the reference vectors; the components *u*^∗^, *v*^∗^ and *w*^∗^ are evaluated in Supplementary Section S7.

Metrics are pooled over all mesh nodes with equal weight and, because a quarter of the nodes lie in small regions where the mesh was locally refined (0.39% of the artery volume), also with volume weights. They are also reported on the 84 regular timesteps and on the 213,437 nodes that never supplied a sample to the data term (unsupervised nodes). Systole is evaluated at *t* = 3.18 s, where the inflow is 98% of its maximum, and diastole at *t* = 3.97 s, where the node-averaged velocity magnitude is minimum.

Jet-band capture (how much of the reference velocity the network recovers within each velocity range) is the ratio of the predicted to the reference mean velocity magnitude within bands of the reference magnitude, *b* ∈ {[0,1), [1,2), [2,3), [3,6), [6, ∞)} in nondimensional units (Supplementary Eq. (S17)); we report it as the percentage by which the network overshoots or falls short of the reference. The fidelity of the inlet waveform is the aggregate relative error of the network inflow (Supplementary Eq. (S18)), and wall shear stress is summarized by its time average and the oscillatory shear index (Supplementary Section S5). Agreement between two waveforms, two maps or two sets of outlet shares is also summarized by the Pearson correlation coefficient *r*.

### 2.8 Flow split and Y-90 dosimetry

The quantity that couples the flow solution to the dose is the cycle-mean flow split. We integrated the normal velocity over each outlet cap at every retained timestep and averaged the fluxes over the cycle (Supplementary Eqs. (S19) and (S20)); negative cycle-mean fluxes have no meaning for embolization and are clipped before normalization. The flow split is then

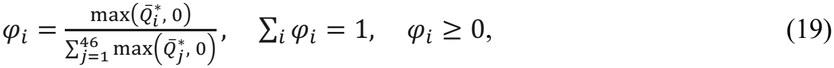

where *φ*_*i*_ is the share of outlet *i* in the cycle-mean outflow and 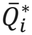 is its cycle-mean flux (Supplementary Eq. (S20)). The discrepancy between two splits is reported as the *L*_1_ sum of the absolute share differences over the 46 outlets, in percent. Because each misplaced share is counted twice, half of this sum is the fraction of the injected activity delivered to a different outlet than in the reference, and the same quantity for the five territories is the fraction delivered to a different territory. We also report the Pearson correlation coefficient *r* between the PINN and reference shares, which measures how closely the points fall on a straight line, not whether that line is the identity.

We computed the absorbed dose with the CFDose pipeline established for this application [1], [5], as implemented for the steady PINN on this geometry [43]. Each outlet receives a share of the injected microspheres in proportion to its flow fraction,

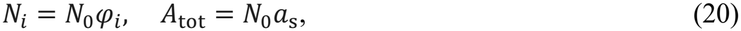

where *N*_*i*_ is the number of spheres delivered to outlet *i, φ*_*i*_ is its flow share (Eq. (19)), and the *N*_0_ glass spheres, each with activity *a*_s_, carry the activity *A*_tot_ delivered to the right lobe in this patient’s treatment [5], modeled here as a single lobar injection (Table 1). The spheres of each outlet are placed uniformly at random in a 4.0 mm cylindrical plug downstream of the outlet cap, rasterized onto a 1.0 mm grid, converted to cumulated decays and convolved with an energy-conserving analytic Y-90 β dose-point kernel; with the Monte Carlo kernel of the original pipeline, the PINN-reference differences change by at most 0.2 percentage points (Supplementary Section S6). The per-voxel absorbed dose is then

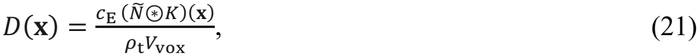

where Ñ (**x**) = *a*(**x**) *τ*_Y_ is the number of decays accumulated in voxel **x** for activity *a*(**x**) and Y-90 mean lifetime *τ*_Y_, *K* is the dose-point kernel normalized to the mean β energy per decay *Ē*_*β*_, ⊛ denotes three-dimensional discrete convolution, *c*_E_ is the conversion from MeV to J, *ρ*_t_ is the tissue density and *V*_vox_ is the voxel volume (values in Table 1). The cumulative dose-volume histogram and the activity delivered to an anatomical territory *S* are

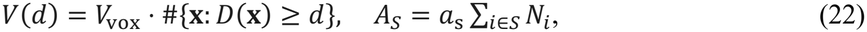

where **x** is a voxel of the dose grid, *D*(**x**) is its dose from Eq. (21) and *d* is a dose threshold. The braces denote the set of all voxels whose dose is at least *d*, and # is the number of voxels in that set. Multiplying this number by the voxel volume *V*_vox_ gives *V*(*d*), the volume of tissue that receives a dose of at least *d*; *V*(*d*) as a function of *d* is the cumulative dose-volume histogram. In the second expression, *N*_*i*_ is the number of spheres delivered to outlet *i* (Eq. (20)), the sum runs over the outlets *i* that belong to territory *S*, and *a*_s_ is the activity of one sphere. *A*_*S*_ is therefore the total activity delivered to territory *S*. We report *V*(1) as the perfused volume, as in [43], the average of *D* within *V*(1) as the mean perfused dose, and *V*(50) to *V*(400) as the isodose volumes *V*_50_ to *V*_400_. To check the energy bookkeeping, we compare the mean dose over the treated right lobe with the single-compartment Medical Internal Radiation Dose (MIRD) estimate [50] (Supplementary Eq. (S24)).

Only the positions of the spheres inside each plug are randomized, and any other difference between the two dose maps is therefore due to the flow split φ alone. Because the microspheres are deposited within millimeters of the outlet cap rather than in the arterioles, as in the original pipeline, we interpret only the volume-based endpoints of Eq. (22); the kernel assumes uniform, water-like tissue, and biological washout is not modeled.

## 3. Results

### 3.1 Training convergence and field-level accuracy

Over the 200,000 training steps, the aggregate loss fell by 4.5 decades and the continuity and momentum residuals by 3.5 to 3.9 decades (Supplementary Figure S1). The outlet-condition residual of the network is about four times that of the reference field itself (Supplementary Section S3), yet its cap pressures differ from those of the reference by only 3.4 Pa (root mean square), 2.6% of the mean cap pressure. On the inlet cap, where the velocity profile is free, the axial velocity of the network follows the skewed profile of the reference (Figure 6): over the 306 cap nodes, the coefficient of determination is 0.996 at systole and 0.94 over the 91 retained timesteps.

**Figure 6.**
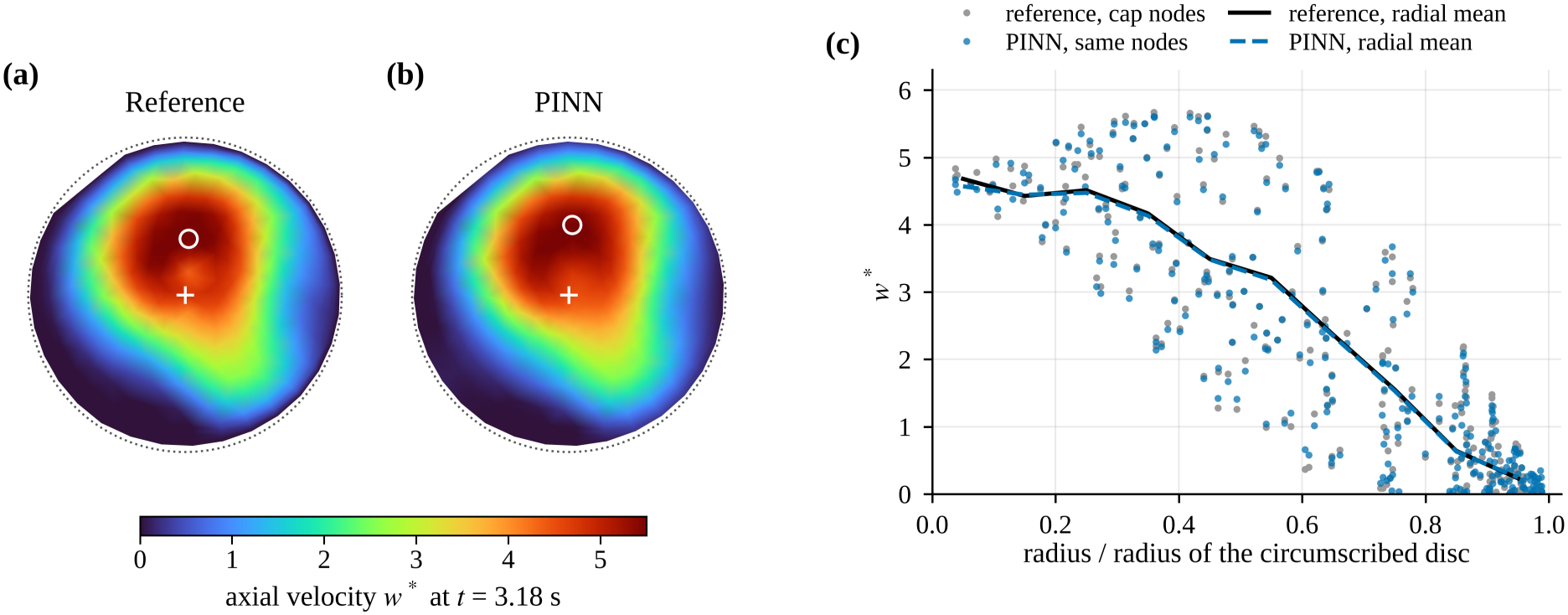
Axial velocity *w*^∗^ on the inlet cap at systole (t = 3.18 s), viewed along the inflow (dotted circle, circumscribed disc; +, centroid; open circle, maximum). (a) Reference, interpolated between the cap nodes. (b) PINN at the same nodes; its profile is not prescribed. (c) Both profiles against radius, with radial means.

Figure 7 shows the fields in coronal view, with each wall point colored by the largest velocity magnitude along the inward normal to the opposite wall (the cross-section maximum). At systole (t = 3.18 s), the velocity-magnitude difference averaged over the mesh nodes is 2.2% of the reference range and the pressure difference 0.24% (Figure 7(b) and (d)). The difference decreases with distance from the inlet (Figure 7(e)), and the PINN under-predicts the velocity magnitude in vessels with a local radius above 0.3 mm and over-predicts it in smaller ones (Figure 7(f)); the cycle-averaged field shows the same pattern, with a difference of 1.7% of the range (Figure 7(e) and (f)).

**Figure 7.**
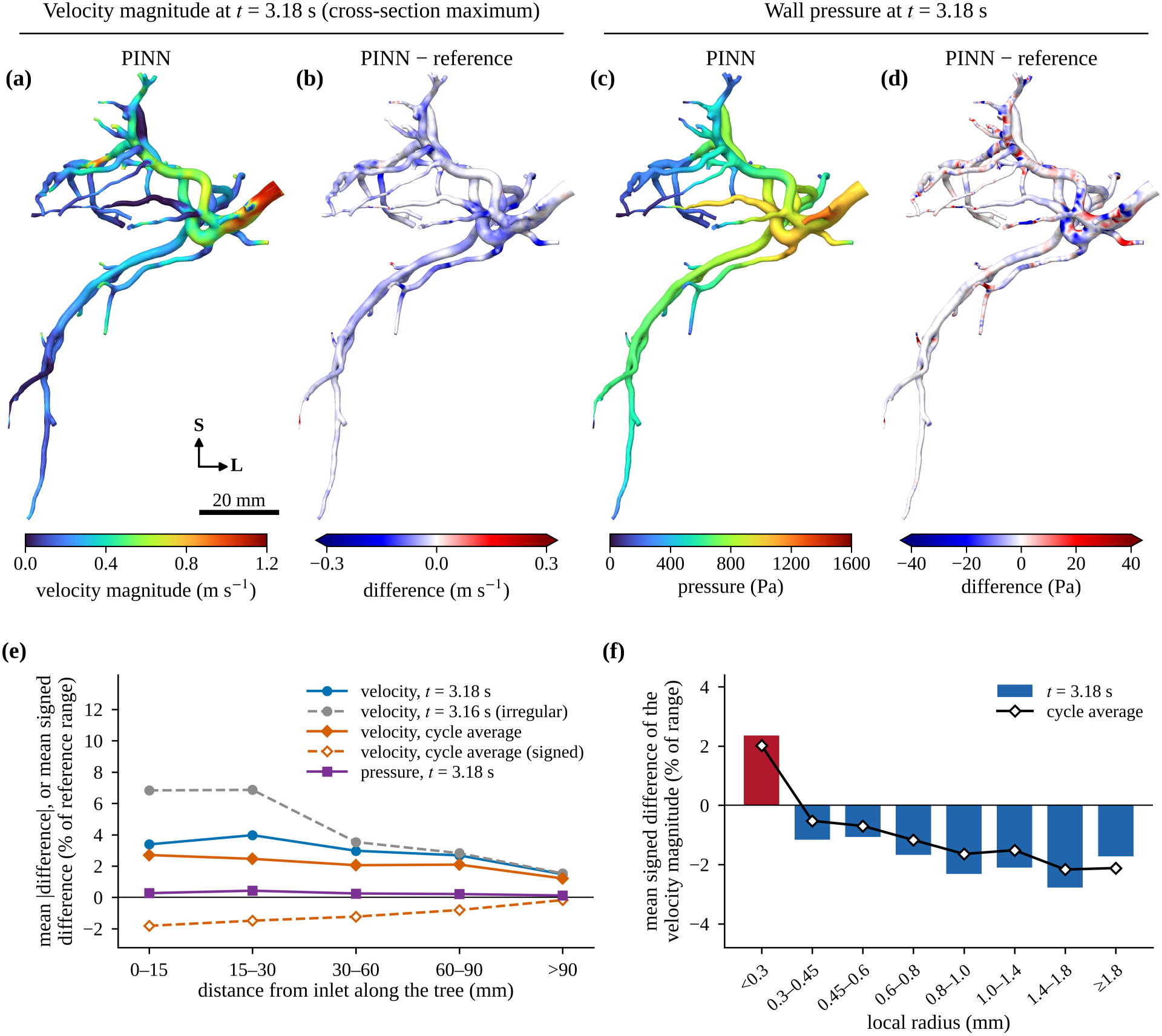
Velocity magnitude and wall pressure at systole (t = 3.18 s). (a) PINN velocity magnitude on the wall (cross-section maximum) and (b) PINN-reference difference. (c) PINN wall pressure and (d) PINN-reference difference. (e) Volume-weighted mean absolute difference (percent of the range of each reference field) by distance from the inlet at systole, at the irregular timestep t = 3.16 s and for the cycle-averaged velocity magnitude, for which the mean signed difference is also shown. (f) Mean signed velocity difference by local radius at systole (bars) and for the cycle average (line). Panels (e) and (f) exclude the finely meshed regions.

Table 2 summarizes the pooled accuracy. Pressure is recovered almost exactly, with an RMSE of 3.0 Pa against a range of 1,500 Pa at systole. For velocity, *R*^2^ is 0.96 for the magnitude and 0.97 for the vector, with RMSEs of 0.022 and 0.025 m s^−1^ against a 1.17 m s^−1^ range at systole and small biases, and the median angle between the predicted and the reference velocity is 2.8° (Supplementary Section S7).

**Table 2.** Pooled accuracy over the 218,437 mesh nodes and the 91 retained timesteps, and its sensitivity to node weighting and to the seven irregular reference timesteps. Errors are given in physical units; the bias is PINN minus reference.

| **Field** | **R<sup>2</sup>** | **R<sup>2</sup>, volume-weighted<sup>a</sup>** | **R<sup>2</sup>, volume-weighted, 84 regular timesteps<sup>b</sup>** | **Relative L<sub>2</sub>** | **RMSE** | **MAE** | **Bias** |
|---|---|---|---|---|---|---|---|
| Velocity magnitude (m s<sup>−1</sup>) | 0.9643 | 0.9555 | 0.9660 | 0.1381 | 0.0220 | 0.0106 | +2.17 × 10<sup>−4</sup> |
| Velocity vector (m s<sup>−1</sup>) | 0.9711 | 0.9634 | 0.9712 | 0.1560 | 0.0249 | 0.0128 | 1.21 × 10<sup>−3</sup> |
| Pressure (Pa) | 0.9998 | 0.9998 | 0.9998 | 0.0086 | 3.04 | 1.16 | −0.06 |

Metrics are computed on the 19.88 million points that survive the pointwise outlier filter (all but 218 points of the full 218,437 × 91 grid), with every node weighted equally unless noted otherwise. <sup>a</sup> Each node weighted by its share of the artery volume. <sup>b</sup> Volume-weighted, on the 84 regular timesteps of Section 2.5. For the velocity vector, the three components are taken together (Section 2.7): RMSE and MAE are the root-mean-square and the mean length of the error vector, and the bias is the length of the mean error vector.

The results change little with the node weighting: with volume weights, the velocity *R*^2^ is 0.96 for both the magnitude and the vector (0.97 on the 84 regular timesteps; Table 2). The unsupervised nodes, 97.7% of the mesh, show whether the network reproduces the reference away from the data, where only the governing equations and the boundary conditions constrain it. On these 213,437 nodes, every pooled *R*^2^ is within 0.003 of its all-node value (Figure 8(a)), although the supervised nodes are fitted more closely: outside the finely meshed regions, the velocity RMSE at the unsupervised nodes is 1.4 times that at the supervised nodes.

**Figure 8.**
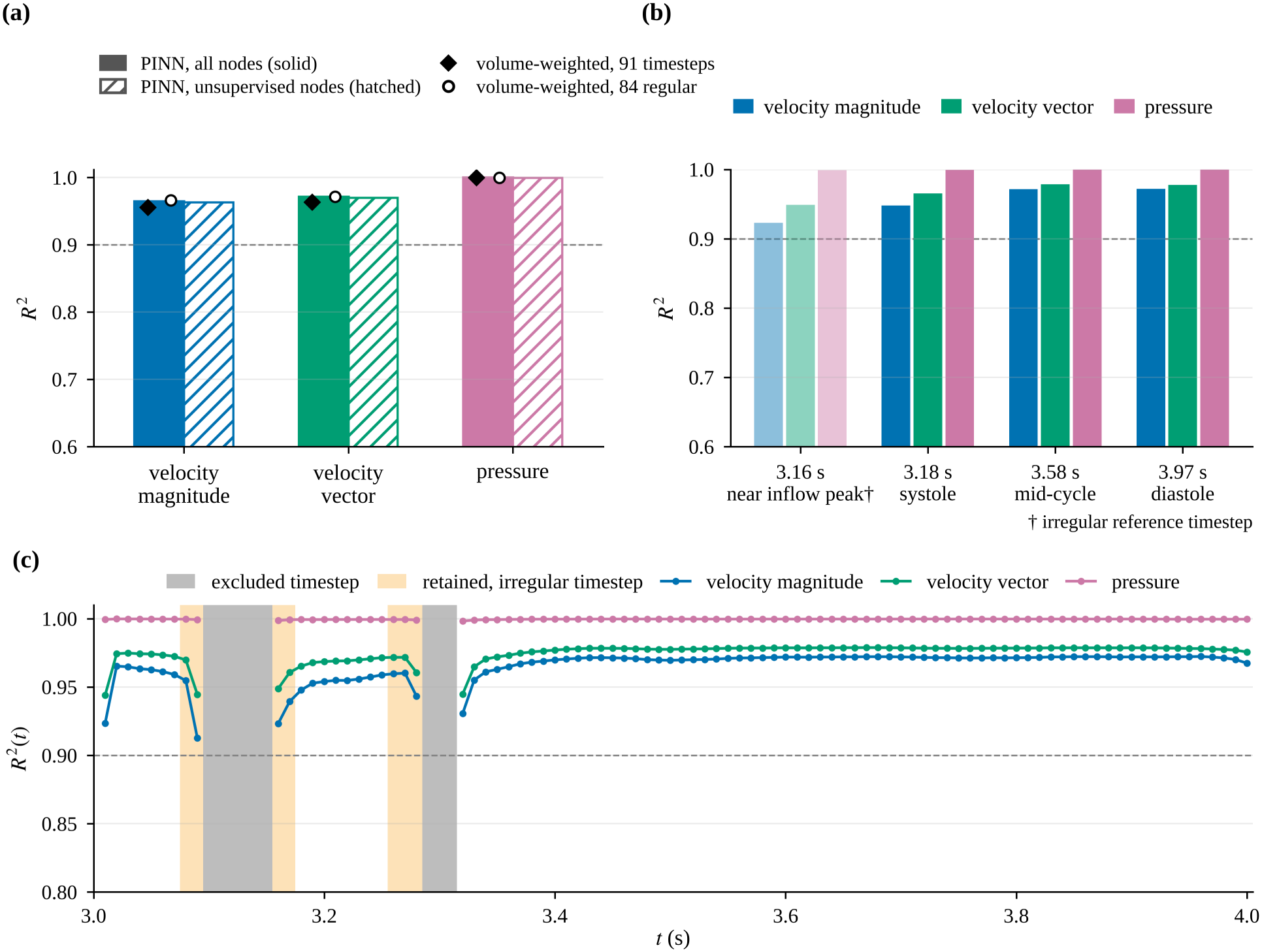
Accuracy of the PINN against the reference. (a) Pooled coefficient of determination on all nodes (solid bars) and on the 213,437 unsupervised nodes, which supplied no data to the training (hatched bars); the two agree to within 0.003. Symbols show volume-weighted values over the 91 retained timesteps (diamonds) and over the 84 regular timesteps, the retained timesteps away from the excluded windows (circles; Section 2.5). (b) *R*^2^ at the irregular timestep nearest the inflow peak (t = 3.16 s, †), at systole, mid-cycle and diastole. (c) *R*^2^ at each retained timestep (gray, excluded; orange, irregular); the dashed lines mark *R*^2^ = 0.9.

### 3.2 Temporal behavior

The accuracy is nearly uniform over the cycle (Figure 8(c)). For the velocity magnitude, the velocity vector and the pressure, *R*^2^ exceeds 0.9 at every retained timestep; the lowest values, 0.91 to 0.93 for the velocity magnitude, occur at the first timestep and next to the excluded windows.

At systole (t = 3.18 s), *R*^2^ of the velocity magnitude and vector is 0.95 and 0.97, against 0.97 and 0.98 in diastole (t = 3.97 s), respectively. For the pressure, *R*^2^ is at least 0.999 at both instants (Figure 8(b) and Supplementary Table S4). The network is therefore less accurate at systole, when the flow is fastest, but the dose depends on the instantaneous fields only through the cycle-mean flow split.

Figure 9 shows three relative differences over the cycle. The velocity magnitude of the PINN, averaged over the artery volume at each timestep, follows the reference waveform closely (Pearson correlation *r* = 0.997) but lies 3.6% below it on average, and by 6% to 18% next to the excluded systolic window.

**Figure 9.**
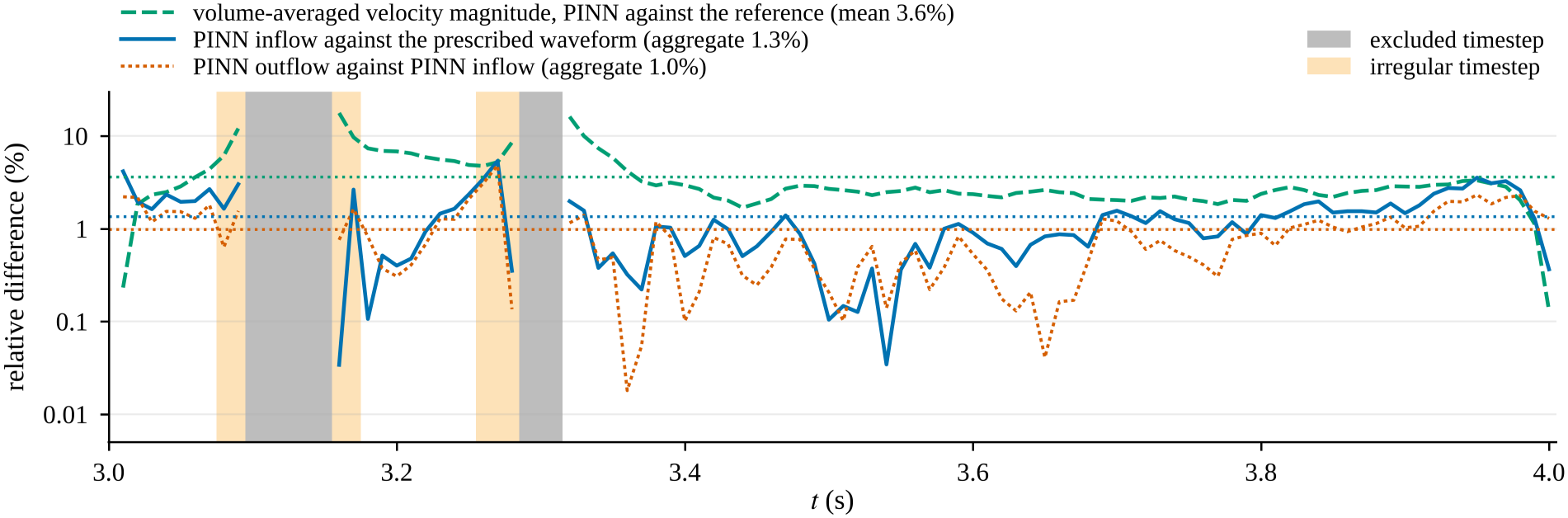
Relative differences over the cardiac cycle (gray bars, excluded timesteps; orange bands, retained but irregular timesteps): volume-averaged velocity magnitude of the PINN against the reference, PINN inflow against the prescribed waveform (Section 2.4) and PINN outflow against PINN inflow, both defined in Supplementary Section S5. Dotted lines mark the mean of the first and the aggregate values of the other two.

The inflow of the network tracks the prescribed waveform with an aggregate relative error of 1.3%, and its outflow differs from its inflow by 1.0% (Figure 9). Inside the excluded windows, the inflow still follows the prescribed waveform to within 2.0%, but the volume-averaged velocity magnitude at t = 3.10–3.15 s is 29% to 40% below what the neighboring systolic timesteps imply; this field is not validated and does not enter the flow split.

### 3.3 Accuracy in fast flow and near the wall

The network reproduces the velocity magnitude well in every velocity range except the fastest (Supplementary Table S5). It overshoots the reference by 3% in the slowest band (|*U*^∗^| < 1), which holds 83% of the space-time points, and falls short by 2–3% in the next two bands, up to |*U*^∗^| = 3. In the two fastest bands, which hold only 0.16% of the points, it falls short by 4% and 23%, but the fastest band occurs only at the irregular timesteps; over the 84 regular timesteps, every occupied band is within 3% of the reference. The overshoot in the slowest band occurs because the network does not fully reach the no-slip state at the wall, where the mesh nodes are concentrated.

The under-prediction of fast flow carries over to the cycle average, whose maximum velocity magnitude is 2% lower than in the reference. Near the wall, the cycle-averaged velocity magnitude of the network is 17% of its volume average instead of zero, and the time-averaged wall shear stress is therefore 26% lower than in the reference, although the two maps are correlated (*r* = 0.74); the oscillatory shear index is only weakly correlated (*r* = 0.22).

### 3.4 Outlet flow split

Both the reference and the PINN conserve mass over the cycle: the cycle-mean outflow, 3.48 mL s^−1^ for the reference and 3.49 mL s^−1^ for the network, equals the inflow to within 0.1% and 0.2%, and at individual timesteps, the outflow of the network differs from its inflow by 1.2% (root mean square). The flow split of Eq. (19) is normalized by the outflow of each solution.

The flow distribution among the outlets closely follows the reference (Figure 10(a)). The Pearson correlation is 0.997, the mean absolute share difference is 0.08 percentage points and *L*_5_ = 3.6%, which means that 1.8% of the injected activity would be assigned to a different outlet. The median relative share error is 2.0%, or 1.4% for the 35 outlets that each carry more than 1% of the flow.

**Figure 10.**
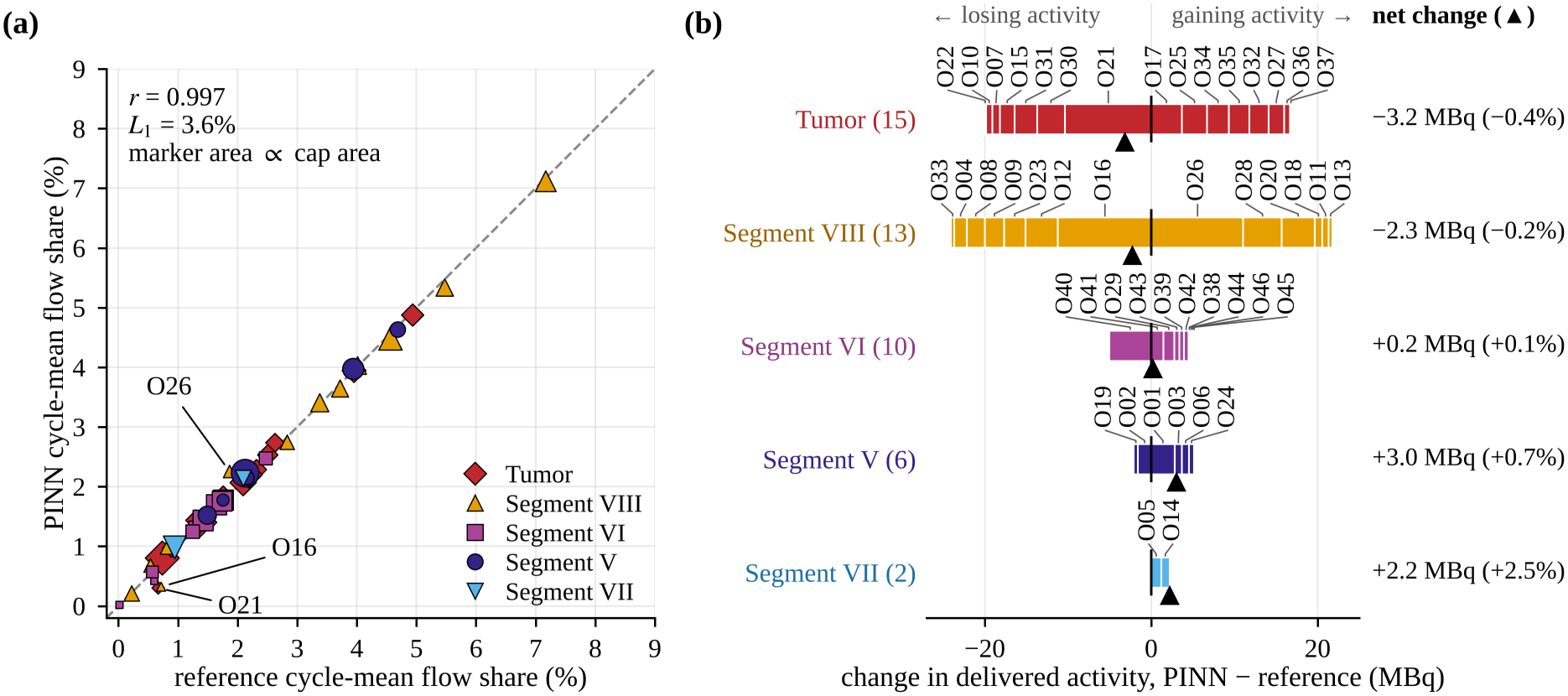
Outlet flow split and territory activities. (a) Cycle-mean flow share of each of the 46 outlets in the PINN against the reference, colored by perfusion territory as in Figure 4; marker area is proportional to cap area, and the dashed line is the identity. The inset gives the Pearson correlation *r* and the *L*_1_ discrepancy (Section 2.8). The largest share errors are at O16 and O26 in segment VIII and at O21 in the tumor territory; no outlet has a reversed cycle-mean flow in the PINN. (b) Change in the activity of each perfusion territory (number of outlets in parentheses) from the reference to the PINN flow split, by outlet (each labeled above the bar); triangles show the net change and its percentage of the reference activity of the territory.

The largest share errors occur at O16 and O26 in segment VIII (−0.39 and +0.39 percentage points). O16 and O21, two of the seven outlets with the smallest caps, keep less than half of their reference share. No outlet has a reversed cycle-mean flow, and as in the reference, the flux entering through the outlet caps is 0.03% of the outflow (Supplementary Section S3 and Table S7).

Relative to their share, the errors are largest at small outlets: the median relative share error is 9% in the third of outlets with the smallest shares, against 2% and 1% in the other two thirds (Spearman rank correlation *r*_s_ = −0.64: the smaller the share, the larger the relative error). Five outlets, which together carry 2.5% of the reference flow, differ by more than a quarter of their share; four of them are among the seven outlets with the smallest caps, where the median relative error is 30%, against 1.8% at the other 39 outlets.

### 3.5 Dosimetric endpoints

The dose endpoints are nearly identical for the two flow splits (Figure 11): the perfused volume is 179.2 mL for the PINN against 179.5 mL for the reference and the mean perfused doses are 746.6 and 745.5 Gy (both 0.2%). The dose-volume histograms and the isodose volumes *V*_50_ to *V*_400_ also reflect close agreement, with differences of 0.2% to 0.3% (Figure 11(c) and Supplementary Table S6). For comparison, repeating the dose calculation with another random placement of the microspheres changes these endpoints by at most 0.05%, three to six times less. The mean dose over the treated right lobe, 138.0 Gy in both calculations, is close to the MIRD estimate of 137.8 Gy.

**Figure 11.**
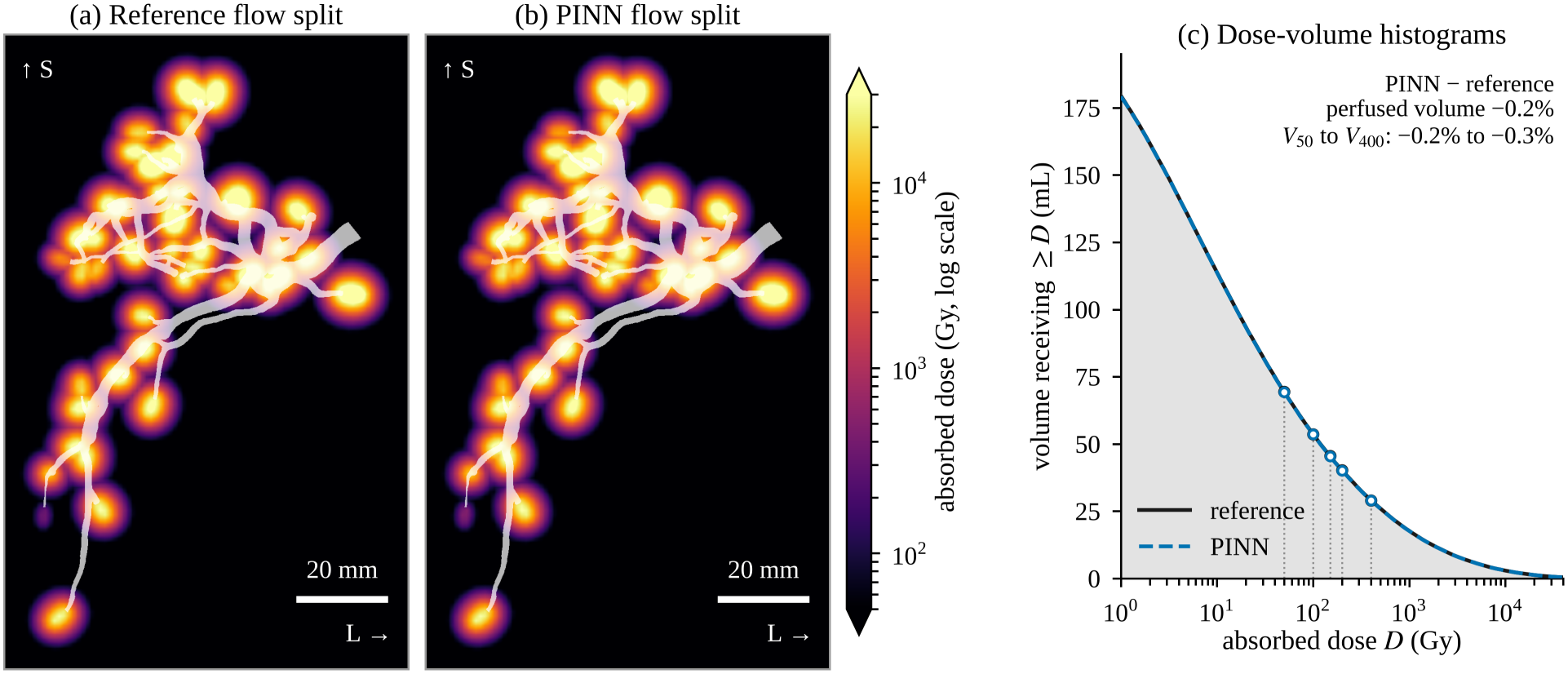
Absorbed dose computed from (a) the reference flow split and (b) the PINN flow split, shown as coronal maximum-intensity projections on a common logarithmic color scale, with the arterial tree in white. Scale bars, 20 mm. (c) Cumulative dose-volume histograms of the reference (solid line, shaded) and PINN (dashed line) dose maps; markers show *V*_50_ to *V*_400_.

The activities of the individual territories agree to within 2.5% (Figure 10(b)), because the gains and losses of individual outlets largely cancel within each territory. In segment VIII, losses of 24 MBq at some of its 13 outlets (11 MBq at O16) are offset by gains of 22 MBq at the others (11 MBq at O26): O16 and O26 lie on the two branches of an artery that feeds ten of these outlets, and while the branch toward O16 receives 17 MBq less than in the reference and the branch toward O26 13 MBq more, the ten outlets together receive only 4 MBq (0.5%) less; the error arises where this artery divides. In the tumor territory, losses of 20 MBq (10 MBq at O21) are offset by gains of 17 MBq. In all, 0.2% of the injected activity is delivered to a different territory than in the reference, against 1.8% to a different outlet.

### 3.6 Variability between training runs

The three seeded repeats (Section 2.6) agree with the first run in every field metric: the pooled coefficients of determination of the velocity magnitude, the velocity vector and the pressure differ by at most 0.005 (Supplementary Table S7). The flow split varies more (Pearson correlation 0.993 to 0.997, *L*_1_ = 3.6% to 5.2%), and the first run, evaluated throughout, is the closest to the reference. In every run, mass is conserved to within 1.1%, no outlet reverses its cycle-mean flow, and the dose endpoints stay within 0.6% of the reference.

Individual outlets and territories vary more: the largest difference in a territory activity ranges from 2.5% to 9.7% across runs, always in segment VI or VII, and 0.2% to 1.5% of the injected activity reaches a different territory. In all four runs, segment VIII receives less activity than in the reference and segments VI and VII receive more (Supplementary Section S9), and the outlets that depart most are among the seven with the smallest caps: O16 keeps 14% to 45% of its reference share, and O21 and O40 receive 0.45 to 2.0 times theirs. The differences are therefore partly systematic and partly random; averaged over the four runs, the flow split has *L*_5_ = 3.0%.

## 4. Discussion

### 4.1 Principal findings

The study has three main findings. First, a single transient PINN can represent a full cardiac cycle of flow through a 46-outlet patient-specific hepatic arterial tree without a mesh, with *R*^2^ values of 0.96 for the velocity magnitude, 0.97 for the velocity vector and above 0.999 for pressure. To our knowledge, this is the largest number of impedance-terminated outlets handled by a transient three-dimensional PINN in a vascular geometry: the three-dimensional aortic model of [25] had five three-element Windkessel outlets and the one-dimensional cerebral network of [20] nine, and a steady PINN study of upper-airway flow had at most four outlets [51], whereas conventional CFD has handled trees of similar size [52].

Impedance-terminated outlets change the problem substantially: on the same geometry with zero-pressure outlets, the steady reference of [43], with its outlet flows assigned to territories as in Section 2.1, delivers 10.8% of the activity to the tumor territory and 47.0% to segment V, against 31.0% and 16.2% for the present transient reference, a change to which the switch from steady to transient flow may also contribute. The PINN and the reference, in contrast, differ by about 0.1 percentage points or less in any territory share (at most 1.3 over the four training runs). With the fluxes constrained directly and outlet weights that follow the pressure level of each outlet, the flow-split discrepancy is 3.6% (3.6% to 5.2% over four runs), against 7.5% to 8.3% with equal weights and unstratified cap samples (Supplementary Section S10).

Second, the remaining differences are concentrated at systole, when the velocity magnitude is most under-predicted, and at the seven outlets with the smallest caps, where the reference itself departs from its outlet condition.

Third, these differences change the dose endpoints by at most 0.3% (0.6% over four runs) and the activity of every territory by at most 2.5% (9.7%), less than the sensitivity of CFD-based predictions to the outlet boundary conditions [6] and to the catheter type, tip position and injection velocity [8], [10], [11], which changed segmental particle shares by up to 20 to 30 percentage points in two of these studies [10], [11]. The largest difference in territory share, 0.1 percentage points (0.9 to 1.3 in the three repeats), is also below the 2.0 to 3.5 percentage points by which CFD-predicted segmental activities differed on average from post-treatment Y-90 PET/CT [9]. The error added by the surrogate is therefore smaller than that of the CFD prediction itself.

These findings agree with the broader literature on PINNs for hemodynamics. The steady PINN on the same geometry also recovered pressure more accurately than velocity [43], likely because pressure is a smoother field whose level is set by the outlet conditions and the assimilated pressure data. Sharp near-wall gradients are the kind of feature that spectral bias makes hard to learn, which motivated Fourier and periodic-activation architectures [34], [35], [36], and resolving them has so far required specialized architectures and training schedules [53] or additional measurements [54]; here, the arterial wall enters only as a no-slip penalty.

### 4.2 Limitations and outlook

This proof-of-concept study has a defined scope that also points to the next steps. It used one patient, one inflow waveform and a single lobar injection, and it focuses on the flow split and the dose rather than near-wall quantities such as wall shear stress (Section 3.3). Extending the PINN across anatomies, boundary conditions and selective injections is the natural continuation and the stage at which it would replace repeated finite-element solutions; we therefore did not benchmark the computational cost here. Validation at peak systole awaits a reference solution that converges over the whole cycle, and both models assume Newtonian blood and rigid walls, as is conventional at these calibers. Finally, as in our previous formulation [5], the microspheres follow the flow split; coupling the PINN to particle tracking would capture the departures from it reported for catheter injections [52].

Within the PINN itself, the clearest gains are expected at the smallest outlets and from the supervision: outlet weights that adapt during training, denser or adaptive sampling of the reference, domain decomposition into proximal and distal subnetworks [55] and hard-constrained boundary conditions [56], [57].

### 4.3 Clinical perspective

Radioembolization is planned and evaluated at the level of the tumor and of liver segments or lobes, not of individual arterial branches: in radiation segmentectomy, for example, the activity is delivered to no more than two segments [58], and personalized dosimetry, used to prescribe the dose to the tumor, has been shown to improve the tumor response [59]. At this level, an individual outlet matters mainly through its contribution to the activity of its segment, and the outlets of the model mark the limit of what the imaging resolves, not the true ends of the vasculature. The agreement that matters for planning is therefore that of the territory activities and of the dose endpoints, which the PINN preserves, more than that of the smallest outlets where the PINN errors are concentrated. Before treatment, the microsphere distribution is currently predicted with a technetium-99m macroaggregated albumin scout injection, which does not always reproduce the Y-90 distribution, in part because of the position of the catheter tip [60]. A flow-based prediction could complement it once a surrogate trained over catheter positions and boundary conditions can be queried for each candidate injection. The present results are a first step in that direction: for one anatomy and one injection, the PINN preserved the quantities on which planning relies.

## 5. Conclusion

A single transient PINN, trained on the Navier-Stokes equations, flux conditions at the inlet and the outlets and a sparse sample of a finite-element solution, reproduced the hemodynamics of a 46-outlet hepatic arterial tree closely enough to preserve the whole-liver Y-90 dose endpoints to within 0.3% and the activity of every perfusion territory to within 2.5% (0.6% and 9.7% over four training runs). The remaining differences are concentrated at the outlets with the smallest caps, whose flow varies between training runs. Improving the treatment of these outlets is therefore the main route toward surrogate-based radioembolization planning.

## Acknowledgments

We thank UC Davis Health for the patient geometry. NVIDIA PhysicsNeMo and PhysicsNeMo Sym (v2) were used for all training. Claude (Anthropic) was used for code-development support and language editing; the authors take full responsibility for all scientific content.

## Ethics statement

This study used imaging data from one patient at UC Davis Health under a protocol approved by the UC Davis Institutional Review Board and was performed in accordance with the ethical standards of the 1964 Declaration of Helsinki and its later amendments.

## Data and code availability

The corresponding author will provide, on reasonable request, the training script and configuration files.

## CRediT authorship contribution statement

Erfan Taatizadeh: Conceptualization, Methodology, Software, Validation, Formal analysis, Investigation, Visualization, Writing (original draft), Writing (review and editing).

Nisanth Kumar Panneerselvam: Resources, Investigation, Data curation, Writing (review and editing).

Emilie Roncali: Conceptualization, Resources, Supervision, Project administration, Funding acquisition, Writing (review and editing).

All authors approved the final version.

