## Supplementary Document for "A transient physics-informed neural network surrogate for patient-specific hepatic arterial hemodynamics and yttrium-90 radioembolization dosimetry"

* Corresponding author: etaatizadeh@ucdavis.edu


This document contains the derivations, the full boundary-condition and dosimetry formulations, the training configuration and the supporting tables and figures to which the main text refers but which it does not reproduce. Equations are numbered from (S1), and figures and tables from S1; references to equations, figures and tables without an S prefix point to the main text.

#### S1. Reference scales and the Womersley identity

The velocity scale is set by the reference inlet mass flow, a scaling constant of 3.60 g $s^{-1}$ that is close to the cycle-mean inflow of 3.70 g $s^{-1}$ (main-text Table 1), spread over the circumscribed inlet disc of diameter $L_{\mathrm{ref}}$,

$$U_{\mathrm{ref}} = \dot{m}_{\mathrm{ref}}/(\rho A_{\mathrm{ref}}), \quad A_{\mathrm{ref}} = \pi L_{\mathrm{ref}}^2/4, \tag{S1}$$

where $\dot{m}_{\mathrm{ref}}$ is the reference inlet mass flow, $\rho$ is the blood density and $A_{\mathrm{ref}}$ is the area of the disc, and the derived time and pressure scales follow directly,

$$T_{\mathrm{ref}} = L_{\mathrm{ref}}/U_{\mathrm{ref}}, \quad P_{\mathrm{ref}} = \rho U_{\mathrm{ref}}^2. \tag{S2}$$

The two groups are not independent once the cycle length is expressed in convective units. Eliminating $\omega$ and $\nu$ between the definitions of the Reynolds and Womersley numbers gives

$$\alpha^2 = \pi\,\mathrm{Re}/\left(2T_{\mathrm{period}}^*\right), \quad T_{\mathrm{period}}^* = T_{\mathrm{period}}/T_{\mathrm{ref}}, \tag{S3}$$

where $\alpha$ is the Womersley number, $\mathrm{Re}$ is the Reynolds number and $T_{\mathrm{period}}^*$ is the cardiac period $T_{\mathrm{period}}$ in units of $T_{\mathrm{ref}}$ (main-text Eqs. (4) and (7)).

#### S2. Frequency sets and parameter accounting of the Fourier encoding

The three frequency sets are

$$F_1 = \{0,\ 0.0221,\ 0.0442,\ 0.0884,\ 0.1767,\ 0.5,\ 1,\ 2,\ 3,\ 4,\ 5\}, \tag{S4}$$

together with $F_2$ = {7, 9, 11, 12, 14, 15, 17, 18, 20, 22, 24} and $F_3$ = {26, 30, 33, 36, 39, 42, 46, 50, 56, 60, 64}. The four smallest non-zero entries of $F_1$ are not arbitrary: they are the first, second, fourth and eighth harmonics of the cardiac cycle expressed in nondimensional time,

$$f_k = k/T_{\mathrm{period}}^* = k/45.28, \quad k = 1,\ 2,\ 4,\ 8, \tag{S5}$$

which evaluate to 0.0221, 0.0442, 0.0883 and 0.1767. The configuration uses 0.0884, twice 0.0442, for $k = 4$, and each of the four features completes $k$ periods per cardiac cycle to within 0.1%. The low band therefore supplies the two largest harmonics of the inlet waveform of main-text Eq. (10), the first and the second, as near-exact basis functions, together with the fourth and the eighth, so that the network does not have to synthesize them by interference between higher-frequency components. Because the encoding is axis-aligned and the same set is applied to all four inputs, a given frequency plays different roles on the spatial and temporal axes.

A single fully connected body of six layers and 256 units per layer, whose weights are shared across the three bands, is applied once per band,

$$\mathbf{h}_m = g_\theta\big(\gamma_m(\boldsymbol{\xi})\big), \quad m = 1,2,3, \tag{S6}$$

where $\mathbf{h}_m$ is the output of band $m$, $g_\theta$ denotes the shared body, $\gamma_m$ the encoding of band $m$ (main-text Eq. (9)) and $\boldsymbol{\xi}$ the four-dimensional input. The three 256-component outputs $\mathbf{h}_m$ are stacked into one 768-component vector, which a single linear layer maps to the four field variables,

$$(u^*, v^*, w^*, p^*) = \mathbf{W}[\mathbf{h}_1; \mathbf{h}_2; \mathbf{h}_3] + \mathbf{b}_{\text{out}}, \tag{S7}$$

where $\mathbf{W}$ and $\mathbf{b}_{\text{out}}$ are the weight matrix and the bias of the output layer. The bands therefore interact only through the weighted sum formed by this layer, not through products inside the hidden layers. Three bands therefore cost one shared body plus a single 768-to-4 output layer rather than three independent networks: 357,380 trainable parameters in all, of which 24,064 are in the first layer of the body, 66,048 in each of the other five (each including 256 weight-normalization gains) and 3,076 in the output layer, which is not weight-normalized; the frequencies themselves are fixed. The forward and backward cost, on the other hand, is three passes through the body, which is why the interior and no-slip batch sizes were reduced relative to a single-band run.

### S3. Inlet waveform, outlet impedances and outlet flux

The prescribed inlet mass flow of main-text Eq. (10) has the coefficients, in $\text{g s}^{-1}$, $a_0 = 3.7$, $(a_1, b_1) = (0.6, 1.8)$, $(a_2, b_2) = (-0.7, 1.1)$, $(a_3, b_3) = (-0.7, 0.1)$, $(a_4, b_4) = (-0.2, 0.1)$, $(a_5, b_5) = (-0.2, 0.0)$, $(a_6, b_6) = (-0.1, 0.0)$, $(a_7, b_7) = (-0.1, 0.0)$ and $(a_8, b_8) = (0.0, 0.0)$. In nondimensional form the prescribed inflow, expressed as the mean axial velocity over the circumscribed inlet disc in units of $U_{\text{ref}}$, is

$$\bar{u}^*_{\text{in}}(t^*) = \dot{m}_{\text{in}}(t_0 + T_{\text{ref}} t^*)/\dot{m}_{\text{ref}}, \tag{S8}$$

where $\dot{m}_{\text{in}}$ is the prescribed mass flow of main-text Eq. (10), evaluated at the time of the reference solution, $t = t_0 + T_{\text{ref}} t^*$, with $t_0 = 3.01$ s the start of the analyzed cycle, and $\dot{m}_{\text{ref}}$ is the reference mass flow of Eq. (S1). The inlet of the reference model is a mass-flow boundary: it fixes the flux through the cap and sets the tangential velocity to zero but does not prescribe a profile. The network is given the same condition (main-text Eqs. (11) and (12)). The flux integral of main-text Eq. (11) is estimated by Monte Carlo quadrature. At every training step, four instants are drawn from a fixed bank of 2,000 instants spread over the cycle, the integral at each instant is estimated from 1,500 area-weighted points on the cap, and the mean of the four squared flux residuals enters the loss; the two tangential components are penalized at a further 1,500 points per step. The cap, with an area of 15.66 $\text{mm}^2$, is 4.6% smaller than the circumscribed disc

(16.41 $mm^2$, Eq. (S1)), because $L_{ref}$ is twice the circumscribed radius of the cap rather than its equivalent-area radius; the prescribed flux is that of the mass flow and does not depend on this difference.

The reference velocity on the cap is skewed (main-text Figure 6(a)): at systole (t = 3.18 s), its maximum, 5.7 $U_{ref}$, lies 0.36 times the disc radius from the centroid. Although the profile of the network is not prescribed, it follows the reference (main-text Figure 6(b) and (c) and Section 3.1). The mean tangential velocity of the network on the cap is 2% of its mean axial velocity, against 0.3% for the reference.

Each outlet cap was paired with the outlet boundary of the reference finite-element model, within the same perfusion territory, whose resistance agrees with the effective resistance of the reference solution at that cap and whose area agrees with the cap area. The effective resistance is half the ratio of the cycle-mean cap pressure to the cycle-mean cap flux, from main-text Eq. (14) with equal resistances. That boundary supplied the impedance of the outlet. The resistances and compliances of the reference finite-element model were converted to SI units and then nondimensionalized by

$$R_{ref} = P_{ref}/\left(U_{ref}L_{ref}^2\right), \quad C_{ref} = L_{ref}^3/P_{ref}, \quad \tau_i = R_iC_i, \tag{S9}$$

where $R_{ref}$ and $C_{ref}$ are the reference resistance and compliance, and $\tau_i$ is the time constant of outlet $i$, with resistance $R_i$ and compliance $C_i$. The first two satisfy $R_{ref}C_{ref} = L_{ref}/U_{ref} = T_{ref}$ identically. A nondimensional time constant $\tau_i^*$ is therefore directly comparable with the nondimensional period $T_{period}^* = 45.28$ without further conversion.

The time constants are short compared with the cardiac period: the median is 0.04% of the period and the largest 3.1%, and the terms with the time derivatives in main-text Eq. (15) matter only at the four outlets with the longest time constants (O14, O44, O01 and O05, 8 to 31 ms). Evaluated on the 84 regular timesteps of the reference field itself, the outlet condition leaves a mean-squared pressure residual of 0.005, against 0.06 if the time derivatives are neglected; the network of the main text leaves 0.018 (main-text Section 3.1).

**Table S1.** Outlet resistances and compliances by perfusion territory, as used in the three-element Windkessel condition of the network and of the reference model, nondimensionalized by $R_{ref} = P_{ref}/\left(U_{ref}L_{ref}^2\right)$ and $C_{ref} = L_{ref}^3/P_{ref}$ with the reference values of main-text Table 1. The time constant $\tau^* = R^*C^*$ is expressed in units of $T_{ref}$, in which the cardiac period is 45.28 $T_{ref}$. The maximum in segment VI, $R^* = 638.1$ at outlet O44, is 8.3 times the resistance of the source parameterization and was kept as listed in the reference impedance table (main-text Section 2.4). Without O44, segment VI spans $R^* = 27.8$ to 250.2 with a maximum $\tau^*$ of 0.191, and all outlets span $R^* = 10.1$ to 504.3.

| Territory | Outlets | Cap area ($mm^2$) | $R^*$ (range) | $C^* \times 10^4$ (range) | max $\tau^*$ |
|---|---|---|---|---|---|
| Tumor | 15 | 12.27 | 16.8–121.1 | 0.93–6.75 | 0.082 |
| Segment VIII | 13 | 11.60 | 10.1–62.8 | 1.02–6.71 | 0.042 |
| Segment VI | 10 | 8.05 | 27.8–638.1 | 0.85–19.50 | 1.244 |
| Segment V | 6 | 7.21 | 61.5–311.9 | 3.02–15.29 | 0.477 |
| Segment VII | 2 | 2.66 | 257.5–504.3 | 14.36–28.12 | 1.418 |
| All | 46 | 41.80 | 10.1–638.1 | 0.85–28.12 | 1.418 |

*In SI units the impedances span R from* $1.06 \times 10^8$ *to* $6.70 \times 10^9$ $Pa\ s\ m^{-3}$ *and C from* $1.79 \times 10^{-13}$ *to* $5.91 \times 10^{-12}$ $m^3\ Pa^{-1}$.

The flux in the outlet condition, main-text Eq. (15), is estimated by stratified sampling. For each outlet, a pool of 4,096 area-weighted surface samples was generated once and divided, by repeated median cuts in the plane of the cap, into 256 cells of equal area, which are grouped four by four into 64 main cells. At each training step, 8 times are drawn uniformly from the cycle, and for each outlet and time one point is drawn from every cell. In each main cell, one of the four points, chosen at random, is evaluated with gradients ($46 \times 8 \times 64 = 23{,}552$ network evaluations per step) and the other three without ($46 \times 8 \times 192 = 70{,}656$ evaluations). The flux is the mean over all 256 points, and its gradient is that of the mean over the 64 points with gradients,

$$Q_i^*(t^*) = \int_{\Gamma_i} \mathbf{u}^* \cdot \hat{\mathbf{n}}_i \, \mathrm{d}S^* \approx \frac{A_i^*}{M} \sum_{m=1}^{M} \mathbf{u}^* \left( \mathbf{x}_{i,m}^*, t^* \right) \cdot \hat{\mathbf{n}}_i, \quad A_i^* = A_i / L_{\mathrm{ref}}^2, \quad M = 256, \tag{S10}$$

where $\hat{\mathbf{n}}_i$ is the outward unit normal of cap $\Gamma_i$, taken as the mean facet normal of the cap, which is planar (the facet-normal dot product is at least 0.9934), $A_i$ is the area of the cap and $\mathbf{x}_{i,m}^*$ is the $m$-th of its $M$ sample points. Because the cells have equal area and one point is drawn from each, Eq. (S10) is an unbiased estimator of the cap flux. Its variance matters because the residual is squared: the expected squared residual exceeds that of the exact flux by the variance of the right-hand side of main-text Eq. (15). With one point per cell, only the variation of the velocity within a cell contributes to this variance: for a parabolic profile on the 46 caps, the variance of the 256-cell estimate is 134 to 161 times lower (median 146) than that of 64 independent points, and that of the 64 points with gradients is 7.7 to 9.7 times lower.

Main-text Eq. (15), which follows from main-text Eq. (14) without approximation, is imposed as a target for the pressure at each of the 64 points with gradients of a cap: its right-hand side minus the term with the time derivative of the cap-mean pressure. The mean of the residual over a cap is then the residual of Eq. (15), and its spread penalizes a pressure that is not uniform over the cap. The two time derivatives are obtained by automatic differentiation of the network with respect to time at 8 further points per outlet and instant, one from each of 8 patches of 32 cells ($46 \times 8 \times 8 = 2{,}944$ evaluations per step), and gradients propagate through them. The squared residual, multiplied by the weight of its outlet, is averaged over the 23,552 evaluations of all 46 outlets, and the 46 flux estimates are summed and enter the mass-balance term at each of the 8 instants. The reference solution satisfies this mass balance to within 0.3% at every retained timestep.

Backflow is suppressed in the same way as at the outlet boundaries of the reference model, which lower the prescribed pressure where fluid would enter. The mean of the squared inward part of the normal velocity over the same 23,552 evaluations enters the loss, and at points where the normal velocity of the network is inward, the pressure residual counts only if the pressure exceeds its target. On the caps of the reference solution, the mean squared inward normal velocity is $1.2 \times 10^{-6}$ in units of the squared reference velocity, against $1.0 \times 10^{-5}$ for the network of the main text. In the network of the main text, the net flux of an outlet is inward at only 1 of the 4,186 pairs of outlet and retained timestep.

The weight of outlet $i$ in the Windkessel term is $w_i = \min[(P_{\max}^{\mathrm{rms}} / P_i^{\mathrm{rms}})^2, 50]$ (main-text Section 2.4), where $P_i^{\mathrm{rms}}$ is the root mean square, over the 91 retained timesteps, of the cap-mean pressure of the reference solution, which ranges from 0.4 Pa at O45 to 554 Pa at O03, and $P_{\max}^{\mathrm{rms}}$ is the largest of these values. Of the 39 outlets weighted in this way, the 12 with a cap pressure above 200 Pa have weights of 1.0

to 6.7, the 16 between 78 and 200 Pa have weights of 8.2 to 47, and the 11 below 78 Pa reach the limit of 50. The median weight is 22 and the mean 25, and the mean over all 46 outlets is 21. The seven outlets with the smallest caps (main-text Section 2.4), each smaller than 0.44 $mm^2$, keep a weight of 1. There, the cap pressure of the reference solution is 1.1 to 1.7 times that predicted by main-text Eq. (14), but because the pressure at these outlets is low (0.3 to 29 Pa in the cycle mean), the departure is at most 28 Pa. During the first 15,000 steps, all weights rise linearly from 1 to these values. At O20, O28 and O33, the pressure enters the residual without a gradient, so that the residual changes the flux of the network but not its pressure.

The weights do not depend closely on the reference. Computed in the same way from the cap pressures of the four networks trained with equal weights (Section S10), they are within 10% of the weights used at 35 to 37 of the 39 outlets, and outside 0.8 to 1.25 times those weights at one or two outlets (O29 in every run).

### S4. Optimizer schedule, training configuration and training history

The trained parameter vector is

$$\theta_{\mathrm{opt}} = \mathrm{argmin}_{\theta} \mathcal{L}(\theta), \tag{S11}$$

where $\theta$ collects the trainable parameters and $\mathcal{L}(\theta)$ is the loss of main-text Eq. (18). It is sought with Adam (main-text reference [49]) under an exponentially decaying learning-rate schedule,

$$\eta_{\mathrm{lr}}(s) = \eta_0 \, \delta^{\sigma}, \quad \sigma = s/s_{\mathrm{d}}, \quad \eta_0 = 10^{-3}, \quad \delta = 0.95, \quad s_{\mathrm{d}} = 2 \times 10^4, \tag{S12}$$

where $\eta_{\mathrm{lr}}$ is the learning rate, $\eta_0$ is its initial value, $\delta$ is the decay factor per period of $s_{\mathrm{d}}$ steps, $s$ is the step index and $\sigma$ the number of decay periods elapsed. The decay is applied continuously rather than in steps, and the learning rate therefore falls smoothly by a factor of 1.67 over the 200,000 steps of the run, from $1.000 \times 10^{-3}$ to $5.987 \times 10^{-4}$. Gradient-norm clipping at 0.5 was applied and was active at every logged step; mixed precision was not used. The batch sizes per step were 4,675 interior collocation points, 5,000 no-slip points, 1,500 points for the tangential inlet condition and 4 × 1,500 for the inlet flux, 1,500 data points and 5,000 initial-condition points. These were drawn from interior and wall pools of 800,000 and 80,000 points, respectively. The Windkessel, backflow and mass-balance terms used 23,552 outlet evaluations per step with gradients and 70,656 without, plus 2,944 more for the time derivatives of the Windkessel term (Section S3).

The interior pool, from which the initial-condition points are also taken, fills the lumen uniformly: candidate points were kept if the generalized winding number of the closed surface classified them as inside, and the kept points reproduce the enclosed volume to within 0.4%. Each point of the interior and wall pools carries one $t^*$, drawn once and uniformly over the cycle. Both pools are therefore fixed sets of space-time points, whereas the Windkessel term draws new times at every step. PhysicsNeMo (main-text reference [44]) sums each pointwise loss over its batch, weighting the inlet points by the cap area they represent, whereas the inlet-flux, Windkessel, backflow and mass-balance terms are means. The nominal weights of Table S2 therefore multiply sums or means, and the resulting effective weights per unit mean-squared residual are $4.7 \times 10^3$ for continuity and for each momentum component, $5 \times 10^3$ for no-slip, $2 \times 10^4$ for the inlet flux and the mass balance, 37.5 for the area-weighted tangential inlet term, 100 to $5 \times 10^3$ for the Windkessel term (depending on the outlet), $10^5$ for the backflow mean, $2.5 \times 10^5$ for the initial condition and $7.5 \times 10^4$

for the data (main-text Figure 5(b)). Training ran on a single NVIDIA RTX 5070 Ti (16 GB) and took 10.32 h of wall-clock time, or 0.186 s per step; the four cardiac cycles of the reference solution (main-text Section 2.5) took 23 h of wall-clock time on a workstation with two 16-core Intel Xeon Gold 5218 processors (2.3 GHz) and 64 GB of memory. Every 100 steps, the validator evaluated all 363,996 validation samples of main-text Section 2.5 in batches of 12,000, and a second validator evaluated the reference at 2,000 further mesh nodes that supply no training sample. Table S2 collects the full configuration, and Figure S1 shows the training history.

Figure S1 is drawn from the raw training logs. Its smoothing is computed on the logarithm of the values in panels (a) to (e), so that the smoothed curve follows the steep initial decrease, and the inlet monitors of panel (f) are the mean velocity magnitude over 500 fixed inlet points. After the first few thousand steps, every smoothed loss decreases and then flattens. The exception is the backflow term, which falls by three decades within 1,000 steps, vanishes at one logged step and, from step 20,000 on, fluctuates between 0.05 and 7. Two of the three components of the no-slip term first rise, about 4-fold and 8-fold, over the first 1,000 steps. The Windkessel and mass-balance terms fall by more than two decades within the first 1,000 steps and the inlet-flux term by 1.4 decades, and all three keep decreasing while they fluctuate. Over the last 10,000 steps, the Windkessel, mass-balance and inlet-flux terms average 11.5, 1.8 and 8.7, and the backflow term 0.6, against $8.00 \times 10^4$, $4.15 \times 10^3$, $1.05 \times 10^4$ and $2.28 \times 10^3$ at initialization; the logged Windkessel term includes the outlet weights of Section S3, which reach their final values at step 15,000.

At the last logged step, which is that of the evaluated network, the aggregate loss is 579, against 535 to 749 at the ten logged steps before it. Averaged over windows of 10,000 steps, the relative error at the 2,000 unseen nodes was still falling by 2.4% to 3.8% per window after 100,000 steps, depending on the field, and it falls by 0.3% to 0.9% per window at the end of the run.

**Table S2.** Network architecture, loss composition and optimizer configuration.

| Setting | Value |
| --- | --- |
| Architecture | Multi-scale Fourier-feature network, 3 bands × 11 frequencies |
| Low band | 0, 0.0221, 0.0442, 0.0884, 0.1767, 0.5, 1, 2, 3, 4, 5 |
| Mid band | 7, 9, 11, 12, 14, 15, 17, 18, 20, 22, 24 |
| High band | 26, 30, 33, 36, 39, 42, 46, 50, 56, 60, 64 |
| Shared body | 6 fully connected layers × 256 units, SiLU activation, weight normalization |
| Inputs and outputs | $(x^*, y^*, z^*, t^*) \rightarrow (u^*, v^*, w^*, p^*)$ |
| Optimizer | Adam, initial learning rate $1 \times 10^{-3}$, exponential decay by a factor of 0.95 per 20,000 steps |
| Gradient clipping | Global norm 0.5 |
| Training steps | 200,000 (10.32 h) |
| Hardware | 1 × NVIDIA RTX 5070 Ti (16 GB) |
| Random seeds | 42 (supervised nodes and training/validation split); network initialization not seeded; three repeats with one global seed each (1, 2 and 3; Section S9) |
| Loss weights | inlet flux $2 \times 10^4$; mass balance $2 \times 10^4$; backflow $10^5$; Windkessel 100, times the weight of the outlet (1 to 50; Section S3); inlet tangential 50; data 50; initial condition 50; no-slip 1; continuity 1; momentum 1 (multiplying batch sums, area-weighted for the tangential inlet term, and the means of the inlet-flux, Windkessel, backflow and mass-balance terms; effective weights in Section S4 and main-text Figure 5(b)) |
| Batch sizes | interior 4,675; no-slip 5,000; inlet tangential 1,500; inlet flux 4 × 1,500; data 1,500; initial condition 5,000; validator 12,000 |
| Collocation pools | interior 800,000 (uniform in the lumen); wall 80,000; per-outlet cap 4,096; inlet flux 2,000 instants |
| Windkessel sampling | stratified (Section S3); 8 times × 64 points × 46 outlets = 23,552 evaluations per step with gradients and 8 × 192 × 46 = 70,656 without; time derivatives at 8 times × 8 points × 46 outlets = 2,944 more |
| Outlet condition | three-element Windkessel with equal proximal and distal resistances (main-text Eq. (14)), in the form of main-text Eq. (15) at all 46 outlets, weighted by outlet (Section S3); backflow suppression and mass balance over all 46 outlets |
| Reference data | 218,437 mesh nodes × 91 timesteps (t = 3.01–4.00 s) |
| Excluded timesteps | t = 3.10–3.15 s and 3.29–3.31 s (unconverged) |
| Irregular timesteps | 7 retained timesteps (t = 3.08, 3.09, 3.16, 3.17 and 3.26–3.28 s), kept in training (main-text Section 2.5) |
| Outlier filter | $\lvert p^* \rvert > 30$ or $\lvert U^* \rvert > 12$ dropped from the data loss |
| Importance sampling | 5,000 fixed nodes, half from the top decile by peak $\lvert U^* \rvert$; 20% of their 454,994 samples supervise, 80% validate |

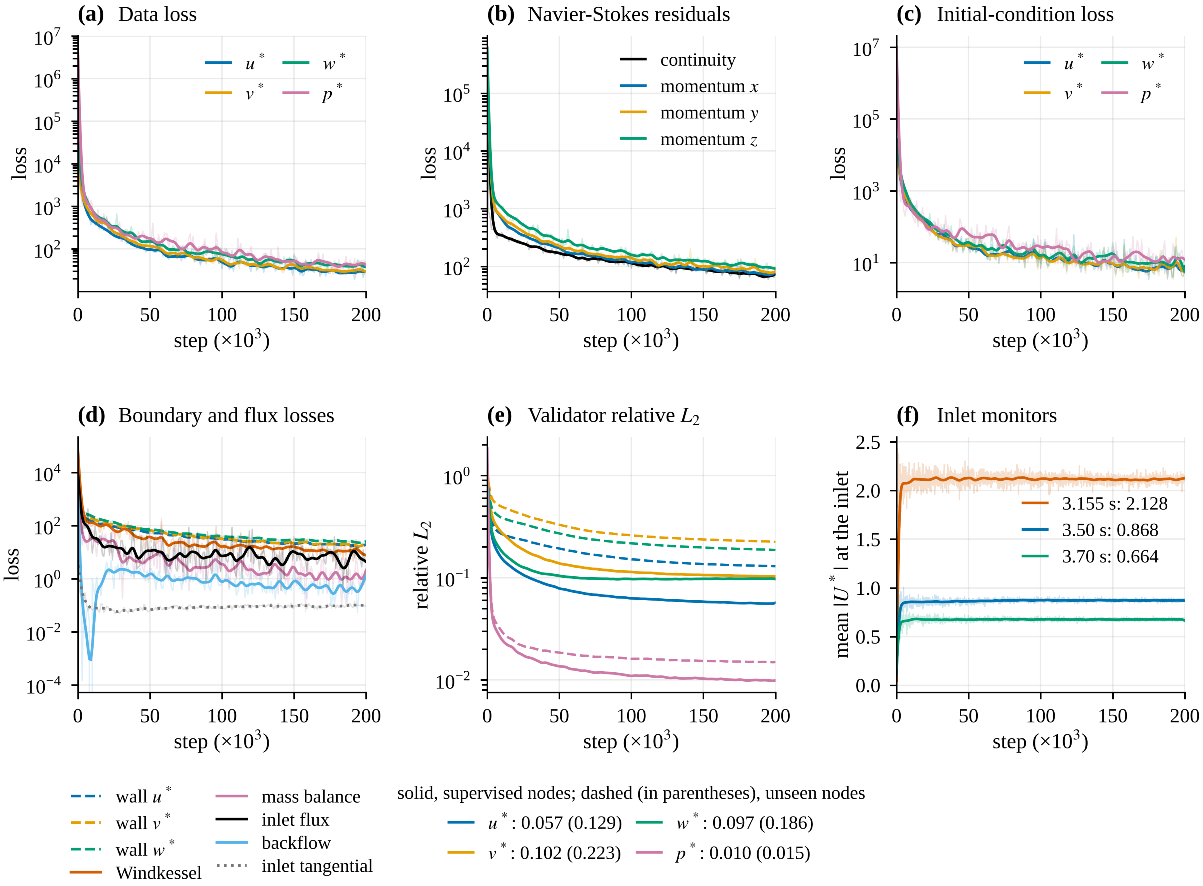


**Figure S1.** Training history of the 200,000-step run of the main text (faint, logged values; lines, zero-phase Gaussian smoothing). (a) Data loss per field. (b) Continuity and momentum residuals. (c) Initial-condition loss. (d) No-slip, inlet, Windkessel, backflow and mass-balance losses. (e) Relative $L_2$ error of the validator after mean subtraction, at the supervised nodes and at 2,000 unseen nodes; at the unseen nodes, $R^2$ reaches 0.983, 0.950, 0.965 and 0.9998 for u, v, w and p. (f) Inlet monitors at t = 3.155, 3.50 and 3.70 s.

### S5. Definitions of the accuracy metrics

Writing $\hat{q}_i$ and $q_i$ for the predicted and reference values of a field $q$ at the $i$-th of the $N$ evaluation points, and $\bar{q}$ for the reference mean over these points, $R^2$ and the relative $L_2$ error are defined as

$$R^2(q) = 1 - \frac{\sum_i (\hat{q}_i - q_i)^2}{\sum_i (q_i - \bar{q})^2}, \quad L_{\mathrm{rel}}(q) = \frac{\|\hat{q} - q\|_2}{\|q\|_2}, \tag{S13}$$

where the double bars denote the Euclidean norm over the $N$ evaluation points, together with the root-mean-square error, mean absolute error and bias, returned to physical units by the scale $s_q$, which is $U_{\mathrm{ref}}$ for the velocity and $P_{\mathrm{ref}}$ for the pressure,

$$\mathrm{RMSE} = s_q [N^{-1} \sum_i (\hat{q}_i - q_i)^2]^{1/2}, \quad \mathrm{MAE} = s_q N^{-1} \sum_i |\hat{q}_i - q_i|, \quad \mathrm{bias} = s_q N^{-1} \sum_i (\hat{q}_i - q_i), \tag{S14}$$

so that the bias separates a systematic offset from the symmetric part of the error. The two measures are linked through a factor that depends only on the reference field, not on the prediction,

$$R^2(q) = 1 - \kappa(q) L_{\mathrm{rel}}(q)^2, \quad \kappa(q) = \frac{\|q\|_2^2}{\|q - \bar{q}\|_2^2}, \tag{S15}$$

with κ = 1.31, 1.23, 1.02 and 3.23 for $u^*$, $v^*$, $w^*$ and $p^*$ on this evaluation set (1.87 for the velocity magnitude and 1.19 for the velocity vector). The two measures therefore carry no independent information and are listed together only for comparison with published studies. The velocity magnitude is $|U^*| = (u^{*2} + v^{*2} + w^{*2})^{1/2}$. For the velocity vector $\mathbf{u}^*$, every square in Eqs. (S13) to (S15) is the squared length of a vector: of the difference between the predicted and the reference vector, of the reference vector, or of its deviation from the mean reference vector. $R^2$, the relative $L_2$ error and the RMSE then combine the three components and do not depend on the orientation of the coordinate axes; the MAE is the mean length of the error vector, and the bias is given as the length of the mean error vector. The angle between the predicted and the reference velocity vector is evaluated at the mesh nodes off the wall, where the reference velocity is not zero (16.98 million of the 19.88 million evaluation points).

Metrics are given both pooled over the whole space-time volume and per timestep. The volume-weighted variants replace every sum over evaluation points by a sum weighted by the node volume, defined as one quarter of the summed volumes of the tetrahedra that share the node, and every factor $N^{-1}$ by the inverse of the summed weights. Cardiac phases were identified from the reference solution by the node-averaged velocity magnitude,

$$t^*_{\mathrm{peak}} = \mathrm{argmax}_{t^*} \langle |U^*_{\mathrm{FEM}}| \rangle_{\Omega}, \quad t^*_{\mathrm{dia}} = \mathrm{argmin}_{t^*} \langle |U^*_{\mathrm{FEM}}| \rangle_{\Omega}, \tag{S16}$$

where $t^*_{\mathrm{peak}}$ and $t^*_{\mathrm{dia}}$ are the nondimensional times of the peak and of diastole, $\langle \cdot \rangle_{\Omega}$ is the mean over the 218,437 mesh nodes and the subscript FEM denotes the finite-element reference. The nine timesteps excluded in main-text Section 2.5 did not converge: there, the peak pressure and velocity magnitude of the reference reach 66 and 31 times the 99.9th percentiles of the regular timesteps, and at eight of them the flux through at least one outlet is reversed. Over the retained timesteps, the maximum falls at t = 3.16 s ($t^* = 6.79$), an irregular timestep next to the excluded inflow peak at t = 3.14 s, and the minimum, which defines diastole, falls at t = 3.97 s ($t^* = 43.47$). Systole is therefore evaluated at $t^*_{\mathrm{sys}} = 7.70$ (t = 3.18 s), the first regular timestep after the peak, where the inflow is still 98% of its peak. The time-averaged wall shear stress and the oscillatory shear index of main-text Section 3.3 are defined at each wall node as $\mathrm{TAWSS} = \int |\boldsymbol{\tau}_w| \, \mathrm{d}t / \int \mathrm{d}t$ and $\mathrm{OSI} = 1/2 \left( 1 - \left| \int \boldsymbol{\tau}_w \, \mathrm{d}t \right| / \int |\boldsymbol{\tau}_w| \, \mathrm{d}t \right)$, where $\boldsymbol{\tau}_w$ is the wall shear stress vector and the integrals over the 91 retained timesteps use the trapezoidal weights of Eq. (S20).

Jet-band capture partitions the evaluation set by the reference velocity magnitude into the bands $b \in \{[0,1), [1,2), [2,3), [3,6), [6,\infty)\}$ in nondimensional units and reports, within each band, the ratio of predicted to reference mean magnitude,

$$\Pi_b = \frac{\langle |U^*_{\mathrm{PINN}}| \rangle_b}{\langle |U^*_{\mathrm{FEM}}| \rangle_b}, \quad \langle \cdot \rangle_b = N_b^{-1} \sum_{i \in b} (\cdot)_i, \tag{S17}$$

where $\Pi_b$ is the capture of band *b*, the subscripts PINN and FEM denote the network and the reference, and $N_b$ is the number of points in band *b*. A value $\Pi_b = 1$ denotes exact capture of that velocity class, $\Pi_b < 1$ under-prediction and $\Pi_b > 1$ over-prediction. Because the bands are defined on the reference field, $\Pi_b$

isolates the amplitude error at a given velocity magnitude. The fidelity of the inlet waveform is quantified by an aggregate relative error over the 91 retained timesteps,

$$\varepsilon_Q = \frac{\sum_k \left|Q^*_{\mathrm{in,PINN}}(t^*_k) - Q^*_{\mathrm{in}}(t^*_k)\right|}{\sum_k \left|Q^*_{\mathrm{in}}(t^*_k)\right|}, \tag{S18}$$

where $t^*_k$ are the retained timesteps in nondimensional time, $Q^*_{\mathrm{in,PINN}}$ is the flux of the network through the inlet cap and $Q^*_{\mathrm{in}}$ is the prescribed waveform, both on the flux scale $U_{\mathrm{ref}}L^2_{\mathrm{ref}}$. The flux of the reference solution through the inlet cap follows the prescribed waveform to within 0.2% at every retained timestep. Equation (S18) is a ratio of sums, not a mean of per-timestep ratios; on these data, the two differ by 0.01 percentage points. Main-text Figure 9 shows the relative difference at each retained timestep, $\left|Q^*_{\mathrm{in,PINN}}(t^*_k) - Q^*_{\mathrm{in}}(t^*_k)\right|/Q^*_{\mathrm{in}}(t^*_k)$, together with the relative difference between the outflow and the inflow of the network, $\left|\sum_i Q^*_i(t^*_k) - Q^*_{\mathrm{in,PINN}}(t^*_k)\right|/Q^*_{\mathrm{in,PINN}}(t^*_k)$, in which the outflow is the sum of the 46 outlet fluxes of Eq. (S19). The aggregate value of the second, 1.0%, is formed as in Eq. (S18), with the inflow of the network in the denominator. The outlet fluxes of the flow split are integrals of the normal velocity over the whole cap, evaluated as a sum over quadrature points with area weights,

$$Q^*_i(t^*_k) = \sum_q a^*_{i,q} \mathbf{u}^*\left(\mathbf{x}^*_{i,q}, t^*_k\right) \cdot \hat{\mathbf{n}}_i, \tag{S19}$$

where $\mathbf{x}^*_{i,q}$ are the quadrature points of cap $i$, $a^*_{i,q}$ are their area weights, which sum to the area of the cap, and $\hat{\mathbf{n}}_i$ is the unit normal of the cap. For the reference field, the points and weights are the centroids and areas of the mesh faces on the cap, with the velocity taken as the mean of the three nodal values, which integrates the linear field exactly. For the network, they are a three-point Gauss rule on each cap triangle of the closed surface after two uniform subdivisions (48 points per triangle). The cap normal is oriented for each outlet by the sign of the reference cycle-mean flux, so that the comparison does not depend on the vertex ordering of the cap facets. The flux is integrated over the cycle with trapezoidal weights on the non-uniform time grid left by the nine excluded timesteps,

$$\bar{Q}^*_i = \frac{\sum_k \Delta_k Q^*_i(t^*_k)}{\sum_k \Delta_k}, \quad \Delta_k = \frac{1}{2}(t_{k+1} - t_{k-1}), \tag{S20}$$

where $\bar{Q}^*_i$ is the cycle-mean flux of outlet $i$, $\Delta_k$ is the weight of the $k$-th retained timestep and $t_k$ is its physical time, with the end weights taken as half the adjacent interval.

### S6. Microsphere placement and the dose-point kernel

The spheres assigned to each outlet are placed uniformly at random in a cylindrical plug that extends the feeding vessel downstream of the outlet cap, with the cap-equivalent radius and an arbitrary fixed length of 4.0 mm; the per-voxel dose maxima are therefore artifacts of the placement model. The plugs are rasterized onto a 1.0 mm isotropic grid of $101 \times 115 \times 128$ voxels, in which each occupied voxel receives the activity of the spheres it contains. Because no biological washout is modeled, the number of $\beta$ decays accumulated in a voxel is its activity multiplied by the Y-90 mean lifetime,

$$\tilde{N}(\mathbf{x}) = \int_0^\infty a(\mathbf{x})\, e^{-t'/\tau_{\mathrm{Y}}}\, \mathrm{d}t' = a(\mathbf{x})\, \tau_{\mathrm{Y}}, \quad \tau_{\mathrm{Y}} = T_{1/2}/\ln 2 = 3.327 \times 10^5 \text{ s}, \tag{S21}$$

where $\tilde{N}(\mathbf{x})$ is the number of decays accumulated in voxel $\mathbf{x}$, $a(\mathbf{x})$ is the activity of the voxel at implantation, $\tau_{\mathrm{Y}}$ is the Y-90 mean lifetime, $t'$ is the time after implantation and $T_{1/2}$ = 64.05 h is the Y-90 physical half-life. The decay map is convolved with an analytic, radially symmetric Y-90 β dose-point kernel, which we use in place of the Monte Carlo kernel of the original CFDose pipeline (main-text reference [5]). Its shell energy follows $r^{1.3}\exp(-r/1.1\ \mathrm{mm})$ out to the maximum β range, and it is normalized so that it conserves the emitted energy,

$$\sum_{\mathbf{x}} K(\mathbf{x}) = \bar{E}_{\beta} = 0.9337\ \mathrm{MeV}, \quad K(\mathbf{x}) = 0 \text{ for } |\mathbf{x}| > R_{\max} = 11\ \mathrm{mm}, \tag{S22}$$

where $K(\mathbf{x})$ is the energy deposited per decay in the kernel voxel at offset $\mathbf{x}$ from the source, $\bar{E}_{\beta}$ is the mean β energy per decay, $R_{\max}$ is the maximum β range and the sum runs over the voxels of the kernel. The total deposited energy is therefore fixed independently of how the spheres are distributed,

$$\sum_{\mathbf{x}} D(\mathbf{x})\, \rho_{\mathrm{t}} V_{\mathrm{vox}} = A_{\mathrm{tot}}\, \tau_{\mathrm{Y}}\, \bar{E}_{\beta}\, c_{\mathrm{E}}, \tag{S23}$$

where $D(\mathbf{x})$ is the dose in voxel $\mathbf{x}$ (main-text Eq. (21)), $\rho_{\mathrm{t}}$ is the tissue density, $V_{\mathrm{vox}}$ is the voxel volume, $A_{\mathrm{tot}}$ is the injected activity and $c_{\mathrm{E}}$ is the conversion from MeV to J. This identity serves as a closure check on the calculation: the reference and PINN calculations can differ only in where this energy is deposited, never in how much. As a further check of the energy bookkeeping, the mean dose over the treated mass is compared with the single-compartment Medical Internal Radiation Dose (MIRD) estimate (main-text reference [50]), whose coefficient, 49.7 Gy kg $\mathrm{GBq}^{-1}$, agrees to within 0.2% with $\tau_{\mathrm{Y}} \bar{E}_{\beta} c_{\mathrm{E}}$ per GBq,

$$D_{\mathrm{organ}} = 49.7\, A_{\mathrm{tot}} / m_{\mathrm{liver}}, \tag{S24}$$

where $D_{\mathrm{organ}}$ is the mean absorbed dose of the treated mass in Gy, $A_{\mathrm{tot}}$ is the injected activity in GBq and $m_{\mathrm{liver}}$ is the treated mass in kg; for $A_{\mathrm{tot}}$ = 2.85 GBq and the 1,028 g treated right lobe (main-text reference [5]), it gives 137.8 Gy. We use the analytic kernel because it can be evaluated directly on the dose grid, whereas the Monte Carlo kernel of the original pipeline is tabulated on 1.016 mm voxels around a source at a voxel corner and must be interpolated. With that Monte Carlo kernel, resampled onto the dose grid, the endpoints of both calculations shift in the same way (perfused volume −12%, mean perfused dose +13%, isodose volumes +14% to +23%), and the PINN-reference differences change by at most 0.2 percentage points.

### S7. Pooled, time-resolved and band-resolved accuracy

The main text reports the accuracy of the velocity through the velocity magnitude and the velocity vector; Tables S3 and S4 list both, together with the three components. The components are those of the coordinate frame in which the network was trained, with the inlet normal along +z (main-text Section 2.4). In a tree whose branches run in many directions, these axes have no anatomical meaning, and the metrics of a single component depend on their orientation. In this frame, the three components have similar RMSEs (0.013, 0.014 and 0.016 m $\mathrm{s}^{-1}$) but carry 45%, 17% and 38% of the variance of the velocity, which makes $R^2$ lowest for $v$. For the same network and reference, $R^2$ of the velocity component along a single direction ranges from 0.921 to 0.987 over all directions, and the lowest of the three component values of a frame ranges from 0.921 to 0.971 over all orientations of the axes. In contrast, $R^2$ of the velocity vector (0.971) and of the velocity magnitude (0.964) is the same in every frame.

The velocity magnitude alone does not register an error in direction. Of the mean squared error of the velocity vector, 78% is the squared error of the magnitude and 22% comes from the angle between the predicted and the reference vector. At the nodes off the wall, this angle has a median of 2.8°; it is below 10° at 80% of the points, below 20° at 90% and above 90° at 1.1%.

**Table S3.** Pooled $R^2$ of the 200,000-step main-text network for the velocity magnitude, the velocity vector (three components taken together, Section S5), the velocity components and the pressure. Values are given on all mesh nodes and on the 213,437 nodes that never supplied a sample to the data term, with equal node weights and with volume weights, over the 91 retained timesteps and over the 84 regular timesteps (main-text Section 2.5). The equal-weight values at the unsupervised nodes are computed on 19.42 million space-time points. On the held-out samples of the 5,000 supervised nodes, the coefficient of determination is 0.9889 for the velocity magnitude, 0.9926 for the velocity vector and 0.9968, 0.9895, 0.9906 and 0.9999 for u, v, w and p. The last four rows give the relative error, the RMSE, the MAE and the bias (PINN minus reference) of Eqs. (S13) and (S14); for the velocity vector, the bias is the length of the mean error vector.

| Metric | Velocity magnitude | Velocity vector | u | v | w | p |
|---|---|---|---|---|---|---|
| $R^2$, all nodes, equal weights, 91 timesteps | 0.9643 | 0.9711 | 0.9825 | 0.9487 | 0.9674 | 0.9998 |
| $R^2$, unsupervised nodes, equal weights, 91 timesteps | 0.9630 | 0.9700 | 0.9819 | 0.9469 | 0.9659 | 0.9998 |
| $R^2$, all nodes, volume-weighted, 91 timesteps | 0.9555 | 0.9634 | 0.9624 | 0.9567 | 0.9671 | 0.9998 |
| $R^2$, unsupervised nodes, volume-weighted, 91 timesteps | 0.9534 | 0.9618 | 0.9611 | 0.9548 | 0.9655 | 0.9998 |
| $R^2$, all nodes, equal weights, 84 regular timesteps | 0.9678 | 0.9737 | 0.9836 | 0.9511 | 0.9717 | 0.9998 |
| $R^2$, all nodes, volume-weighted, 84 regular timesteps | 0.9660 | 0.9712 | 0.9680 | 0.9619 | 0.9775 | 0.9998 |
| $R^2$, unsupervised nodes, volume-weighted, 84 regular timesteps | 0.9640 | 0.9697 | 0.9668 | 0.9602 | 0.9760 | 0.9998 |
| Relative $L_2$ error, all nodes, equal weights, 91 timesteps | 0.1381 | 0.1560 | 0.1156 | 0.2041 | 0.1788 | 0.0086 |
| RMSE, all nodes, equal weights, 91 timesteps ($m\ s^{-1}$; p in Pa) | 0.0220 | 0.0249 | 0.0130 | 0.0137 | 0.0162 | 3.04 |
| MAE, all nodes, equal weights, 91 timesteps ($m\ s^{-1}$; p in Pa) | 0.0106 | 0.0128 | 0.0061 | 0.0062 | 0.0069 | 1.16 |
| Bias, all nodes, equal weights, 91 timesteps ($10^{-3}\ m\ s^{-1}$; p in Pa) | +0.217 | 1.21 | −1.08 | −0.284 | −0.468 | −0.06 |

**Table S4.** Accuracy at characteristic instants and per-timestep statistics. The inflow peaks at the excluded timestep t = 3.14 s; the nearest retained timestep, t = 3.16 s, is irregular, and systole is evaluated at t = 3.18 s (main-text Section 2.7).

| Metric | Velocity magnitude | Velocity vector | u | v | w | p |
|---|---|---|---|---|---|---|
| $R^2$, near the inflow peak (t = 3.16 s, irregular timestep) | 0.9231 | 0.9487 | 0.9662 | 0.9186 | 0.9445 | 0.9986 |
| $R^2$, systole (t = 3.18 s) | 0.9478 | 0.9652 | 0.9765 | 0.9339 | 0.9661 | 0.9993 |
| $R^2$, mid-cycle (t = 3.58 s) | 0.9715 | 0.9785 | 0.9865 | 0.9597 | 0.9770 | 0.9997 |
| $R^2$, diastole (t = 3.97 s) | 0.9719 | 0.9777 | 0.9864 | 0.9552 | 0.9766 | 0.9996 |
| Median per-timestep $R^2$, 91 timesteps | 0.9712 | 0.9781 | 0.9864 | 0.9578 | 0.9763 | 0.9997 |
| Median per-timestep $R^2$, 84 regular timesteps | 0.9712 | 0.9782 | 0.9865 | 0.9581 | 0.9767 | 0.9997 |
| Minimum per-timestep $R^2$, 91 timesteps (velocity vector, u and v at t = 3.01 s; velocity magnitude and w at 3.09 s; p at 3.32 s) | 0.9126 | 0.9439 | 0.9652 | 0.8921 | 0.9107 | 0.9982 |
| Minimum per-timestep $R^2$, 84 regular timesteps (velocity magnitude, velocity vector, u, v and w at t = 3.01 s; $p$ at t = 3.32 s) | 0.9234 | 0.9439 | 0.9652 | 0.8921 | 0.9390 | 0.9982 |
| Fraction of timesteps with $R^2 > 0.9$, 91 timesteps | 100% | 100% | 100% | 97.8% | 100% | 100% |
| Fraction of timesteps with $R^2 > 0.9$, 84 regular timesteps | 100% | 100% | 100% | 97.6% | 100% | 100% |

**Table S5.** Velocity-magnitude capture by band of the reference magnitude $\left|U^*\right|$, defined as the ratio of the predicted to the reference mean magnitude among the points whose reference magnitude falls in the band. Bands are in nondimensional units (1 unit = 0.2070 m $s^{-1}$); counts and shares refer to the 19,877,549 classified space-time points of the 91 retained timesteps, with equal node weights. The last two columns give the capture over the 84 regular timesteps and with volume weights.

| Band | Space-time points | Share of total | Capture | Capture, 84 regular timesteps | Capture, volume-weighted |
|---|---|---|---|---|---|
| [0, 1) | 16,467,337 | 82.8% | 1.030 | 1.026 | 0.971 |
| [1, 2) | 2,850,249 | 14.3% | 0.971 | 0.976 | 0.935 |
| [2, 3) | 527,676 | 2.65% | 0.979 | 0.982 | 0.937 |
| [3, 6) | 31,278 | 0.157% | 0.958 | 0.978 | 0.939 |
| [6, ∞) | 1,009 | 0.0051% | 0.769 | no points | 0.715 |

### S8. Dosimetric endpoints

Table S6 lists the dosimetric endpoints of the reference and PINN flow splits that main-text Section 3.5 summarizes.

**Table S6.** End-to-end dosimetric comparison of the reference and PINN flow splits (main-text Section 3.5). The two calculations share every dosimetry input ($1.14 \times 10^6$ glass microspheres with 2.85 GBq in total, a 1.0 mm grid and one Y-90 kernel), and only the distribution of the spheres over the 46 outlets differs. Differences and percentages are computed from unrounded values.

| Endpoint | Reference | PINN | Δ | Δ (%) |
|---|---|---|---|---|
| Perfused volume ($D \geq 1$ Gy) | 179.5 mL | 179.2 mL | −0.3 mL | −0.2% |
| Mean perfused dose | 745.5 Gy | 746.6 Gy | +1.1 Gy | +0.2% |
| $V_{50}$ | 69.4 mL | 69.3 mL | −0.1 mL | −0.2% |
| $V_{100}$ | 53.7 mL | 53.5 mL | −0.1 mL | −0.3% |
| $V_{150}$ | 45.5 mL | 45.4 mL | −0.1 mL | −0.3% |
| $V_{200}$ | 40.3 mL | 40.2 mL | −0.1 mL | −0.3% |
| $V_{400}$ | 29.0 mL | 29.0 mL | −0.1 mL | −0.2% |
| Tumor activity | 0.883 GBq | 0.880 GBq | −0.003 GBq | −0.4% |
| Segment VIII activity | 1.057 GBq | 1.055 GBq | −0.002 GBq | −0.2% |
| Segment VI activity | 0.363 GBq | 0.363 GBq | +0.000 GBq | +0.1% |
| Segment V activity | 0.461 GBq | 0.464 GBq | +0.003 GBq | +0.7% |
| Segment VII activity | 0.087 GBq | 0.089 GBq | +0.002 GBq | +2.5% |

### S9. Variability between training runs

The training of the main text was repeated three times with the same code and configuration, each time with one global random seed (1, 2 and 3). The seed fixes the network initialization, the order of the mini-batches, the collocation, wall, inlet and initial-condition points, the sampling of the outlet caps and the choice of the 5,000 supervised nodes and of their training samples. In the run of the main text, the supervised nodes and their training samples were drawn with seed 42 and the collocation and boundary points with the default seed of the framework, whereas the network initialization, the order of the mini-batches and the sampling of the outlet caps were not seeded (Table S2). The four runs therefore differ in every random draw. Each repeat ran for 200,000 steps and was evaluated like the run of the main text, on all mesh nodes and the 91 retained timesteps (Table S7).

The field metrics and the residual of the outlet condition vary little between the runs. The discrepancy of the flow split is 3.6% to 5.2% and is lowest in the run of the main text, no run has an outlet with a reversed cycle-mean flow, and the dose endpoints stay within 0.6% of the reference. The territory activities deviate in the same direction in every run, with segment VIII low and segments VI and VII high, although by less in the run of the main text than in the repeats: segment VIII receives 0.2% to 3.6% less activity than in the reference (0.1 to 1.3 percentage points of the injected activity), segment VI 0.1% to 9.7% more and segment VII 2.5% to 4.6% more, whereas the tumor territory stays within 2.1% and segment V within 2.8%. O16, which carries 0.7% of the reference flow, keeps 14% to 45% of its reference share and accounts for a third to more than half of the deficit of segment VIII in the three repeats. The flow split averaged over the four runs differs from the reference split by 3.0% in the measure of main-text Section 2.8, against 3.6% to 5.2% for the individual runs; averaging over training runs therefore removes part of the error.

**Table S7.** Run-to-run variability: the run of the main text and three seeded repeats of the same training (Section S9), each evaluated on all mesh nodes and the 91 retained timesteps with the estimators of the main text. The coefficients of determination are pooled with equal node weights, and the flow-split discrepancy is that of main-text Section 2.8. Dose endpoints and territory activities are given as differences from the reference in percent. The residual of the outlet condition is that of main-text Eq. (15) on the 84 regular timesteps, and the cap pressure is compared with the reference over the outlets and the retained timesteps.

| Quantity | Main run | Seed 1 | Seed 2 | Seed 3 |
| --- | --- | --- | --- | --- |
| $R^2$ of the velocity magnitude | 0.9643 | 0.9604 | 0.9654 | 0.9625 |
| $R^2$ of the velocity vector | 0.9711 | 0.9673 | 0.9722 | 0.9697 |
| $R^2$ of u | 0.9825 | 0.9806 | 0.9838 | 0.9808 |
| $R^2$ of v | 0.9487 | 0.9426 | 0.9488 | 0.9412 |
| $R^2$ of w | 0.9674 | 0.9624 | 0.9687 | 0.9693 |
| $R^2$ of p | 0.9998 | 0.9997 | 0.9997 | 0.9998 |
| Outflow against inflow over the cycle (%) | −0.1 | +0.2 | +0.6 | +1.1 |
| Inlet flow error, Eq. (S18) (%) | 1.3 | 1.6 | 1.7 | 1.4 |
| Flow split, Pearson correlation | 0.997 | 0.994 | 0.996 | 0.993 |
| Flow split, discrepancy (%) | 3.6 | 5.2 | 4.0 | 5.2 |
| Outlets off by more than a quarter of their share | 5 | 7 | 2 | 4 |
| Outlets with a reversed cycle-mean flow | none | none | none | none |
| Perfused volume (%) | −0.2 | +0.2 | −0.3 | −0.1 |
| Mean perfused dose (%) | +0.2 | −0.2 | +0.3 | +0.1 |
| $V_{50}$ to $V_{400}$ (%) | −0.2 to −0.3 | +0.0 to +0.2 | −0.4 to −0.6 | −0.2 to −0.4 |
| Tumor activity (%) | −0.4 | +2.1 | −0.2 | −1.2 |
| Segment VIII activity (%) | −0.2 | −3.6 | −2.4 | −3.0 |
| Segment VI activity (%) | +0.1 | +5.7 | +3.2 | +9.7 |
| Segment V activity (%) | +0.7 | −1.2 | +2.8 | +0.8 |
| Segment VII activity (%) | +2.5 | +4.5 | +3.5 | +4.6 |
| Activity in a different territory (%) | 0.2 | 1.5 | 1.0 | 1.5 |
| Outlet condition, mean-squared residual | 0.018 | 0.029 | 0.029 | 0.027 |
| Cap pressure, root-mean-square difference (Pa) | 3.4 | 5.0 | 4.5 | 6.2 |
| Flux entering through the outlets (% of the outflow) | 0.03 | 0.03 | 0.02 | 0.03 |

### S10. Effect of the outlet treatment and of the training length

The outlet treatment of the main text was reached in three steps. Each stage was trained four times, once with the seeding of the main-text run and three times with one global seed each (1, 2 and 3), and evaluated with the estimators of the main text (Table S8). In configuration A, every outlet has a weight of 1 in the Windkessel term, the 64 cap points of each outlet and instant are drawn independently from the pool of the cap, the backflow weight is $10^4$ and the training runs for 100,000 steps. Configuration B adds the stratified cap samples and the outlet weights of Section S3, configuration C raises the backflow weight to $10^5$, and configuration D, that of the main text, continues the runs of C to 200,000 steps.

From A to B, the discrepancy of the flow split falls from 7.5–8.3% to 4.2–6.1% and the largest difference in a dose endpoint from 0.5–2.4% to 0.2–0.6%, with unchanged accuracy of the fields. The flux entering through the outlets, however, stays at about 0.2% of the outflow, seven times that of the reference (0.03%), and the outlet with the lowest pressure, O45, has a reversed cycle-mean flow in two of the four runs. The tenfold backflow weight of C lowers this flux to 0.02–0.06% of the outflow and removes the reversed outlets, again without a change in the accuracy of the fields. Doubling the training length (D) raises the coefficient of determination of the velocity magnitude, of the velocity vector and of every velocity component in every run, and it lowers both the residual of the outlet condition and the discrepancy of the flow split in every run, the latter to 3.6–5.2%. The largest difference in a territory activity does not improve in the same way: its range over the four runs is 5.4–9.8% in A and 2.5–9.7% in D, because it is set by single small outlets whose flow varies between runs (main-text Section 3.6).

**Table S8.** Outlet treatment and training length, with four training runs each (one seeded like the run of the main text and three with global seeds 1 to 3); entries give the range over the four runs. A: equal weights of all outlets in the Windkessel term, independent cap samples, backflow weight $10^4$, 100,000 steps. B: A with the stratified cap samples and the outlet weights of Section S3. C: B with a backflow weight of $10^5$. D: C continued to 200,000 steps, the configuration of the main text. All quantities are defined as in Table S7.

| Quantity | A | B | C | D (main text) |
|---|---|---|---|---|
| $R^2$ of the velocity magnitude | 0.9524–0.9567 | 0.9500–0.9584 | 0.9503–0.9571 | 0.9604–0.9654 |
| $R^2$ of the velocity vector | 0.9599–0.9643 | 0.9577–0.9657 | 0.9575–0.9652 | 0.9673–0.9722 |
| $R^2$ of u | 0.9737–0.9778 | 0.9729–0.9780 | 0.9736–0.9794 | 0.9806–0.9838 |
| $R^2$ of v | 0.9235–0.9367 | 0.9226–0.9375 | 0.9200–0.9340 | 0.9412–0.9488 |
| $R^2$ of w | 0.9594–0.9621 | 0.9552–0.9635 | 0.9550–0.9621 | 0.9624–0.9693 |
| Outflow against inflow over the cycle (%) | −2.1 to +0.8 | −0.3 to +3.9 | −1.7 to +1.8 | −0.1 to +1.1 |
| Flow split, discrepancy (%) | 7.5–8.3 | 4.2–6.1 | 3.9–5.6 | 3.6–5.2 |
| Outlets off by more than a quarter of their share | 6–9 | 4–7 | 4–7 | 2–7 |
| Runs with a reversed cycle-mean outlet flow | 2 of 4 (O33) | 2 of 4 (O45) | none | none |
| Flux entering through the outlets (% of the outflow) | 0.16–0.26 | 0.23–0.24 | 0.02–0.06 | 0.02–0.03 |
| Outlet condition, mean-squared residual | 0.059–0.078 | 0.041–0.052 | 0.027–0.056 | 0.018–0.029 |
| Cap pressure, root-mean-square difference (Pa) | 5.6–7.7 | 4.5–6.7 | 3.9–6.4 | 3.4–6.2 |
| Largest difference in a territory activity (%) | 5.4–9.8 | 1.6–8.4 | 3.0–7.8 | 2.5–9.7 |
| Activity in a different territory (%) | 1.3–1.9 | 0.4–1.4 | 0.4–1.3 | 0.2–1.5 |
| Dose endpoints, largest difference (%) | 0.5–2.4 | 0.2–0.6 | 0.1–0.5 | 0.2–0.6 |
